# Epigenetic Cooperation between NSD2 and BRD2 Drives Malignant Cell States in Glioblastoma

**DOI:** 10.64898/2026.12.25.776543

**Authors:** Bin Lu, Qiyi Yu, Mansi Solanki, Shuo Zhang, Sanah Langer Sheregar, Laurence Haddadin, Andrew Wong, Frank Furnari, Alessandro Vasciaveo, Xueqin Sun

## Abstract

Glioblastoma (GBM) is a devastating brain malignancy characterized by extensive cellular plasticity and therapeutic resistance. However, the epigenetic mechanisms sustaining aggressive malignant cellular states remain poorly understood. Here, we identify a proliferative hybrid cell state combining neural progenitor and mesenchymal features, characterized by elevated expression of the histone methyltransferase NSD2. Unbiased functional genetic screens reveal NSD2 as a preferential epigenetic dependency in GBM. Mechanistically, proximity proteomics uncovers the BRD2 as a molecular partner of NSD2, and together they extensively co-occupy genomic regulatory regions and cooperatively maintain chromatin accessibility and mesenchymal transcriptional programs. Moreover, NSD2 sustains BRD2 protein stability by limiting its proteasomal degradation, revealing an additional mechanism underlying their functional cooperation. Genetic disruption of either regulator suppresses mesenchymal transcriptional programs, impairs GBM proliferation and tumor growth, and prolongs survival in orthotopic xenograft models. Analysis of independent patient cohorts further associates the neural progenitor/mesenchymal hybrid phenotype with elevated *NSD2* and *BRD2* expression and shorter overall survival. Collectively, our findings uncover a previously unrecognized partnership between two epigenetic regulators that sustains malignant cellular identity and tumor fitness, establishing the NSD2-BRD2 axis as a promising therapeutic vulnerability and highlighting the potential of targeting the epigenetic machinery underlying GBM heterogeneity and plasticity.

## Introduction

Glioblastoma (GBM) remains an incurable brain malignancy, with therapeutic failure largely attributable to its profound cellular heterogeneity and plasticity ^1^. Despite aggressive multimodal therapy, recurrence is nearly universal, reflecting the remarkable capacity of GBM cells to adapt to therapeutic pressure ^2,3^. Genetic, epigenetic, and microenvironmental cues collectively shape intratumoral heterogeneity, giving rise to diverse transcriptional programs, developmental hierarchies, and malignant cellular identities. Bulk transcriptomic profiling has classified GBM into three major molecular subtypes, namely, classical (CL), mesenchymal (MES), and proneural (PN) ^4–6^. Single-cell transcriptomic analyses have further revealed that individual tumors harbor malignant cells spanning multiple transcriptional states, while spatial and longitudinal studies demonstrate that the composition of these states evolves during tumor progression and treatment ^5,7–9^. These observations establish cellular heterogeneity as a dynamic rather than static feature of GBM biology.

A fundamental mechanism underlying this heterogeneity is cellular plasticity. Lineage-tracing studies demonstrate that individual GBM cells can generate multiple transcriptional states observed in patient tumors ^6^. Although genetic alterations involving *CDK4*, *PDGFRA*, *EGFR*, and *NF1* predispose malignant cells toward particular cellular states, they do not rigidly determine cellular identity. Instead, reversible state transitions enable tumor cells to adapt to changing environmental and therapeutic pressures, evade treatment, and reconstitute heterogeneous tumor populations. A particularly clinically relevant manifestation of this plasticity is the acquisition of mesenchymal identity, which is associated with enhanced invasiveness, therapeutic resistance, and unfavorable clinical outcomes ^5,10,11^. GBM frequently undergoes a mesenchymal shift at recurrence ^12^, and MES recurrence correlates with shorter intervals between surgical resections ^13^. Although signaling pathways such as NF-κB have been implicated in promoting MES transitions ^11,14,15^, the epigenetic mechanisms that establish and sustain MES identity remain poorly understood.

Epigenetic regulation has emerged as a central determinant of cancer cell identity and plasticity ^16–18^. Recurrent genetic alterations in histone methyltransferases (HMTases), including mixed-lineage leukemia (MLL) ^19^, disruptor of telomeric silencing 1-like (DOT1L) ^20^, nuclear receptor-binding SET [Su(var)3-9, Enhancer-ofzeste, and Trithorax] domain-containing protein 2 (NSD2) ^21–23^, and enhancer of zeste homolog 2 (EZH2) ^24,25^, underscore the fundamental contribution of epigenetic dysregulation to oncogenesis. NSD2, also known as MMSET (multiple myeloma SET domain) or WHSC1 (Wolf-Hirschhorn syndrome candidate 1), catalyzes mono- and di-methylation of histone H3 lysine 36 (H3K36me1/2), thereby shaping chromatin organization and transcriptional programs ^26–29^. NSD2 is frequently dysregulated through amplification, mutation, or chromosomal translocation across diverse malignancies ^27,30–33^. Accumulating evidence implicates NSD2 in sustaining tumor cell proliferation, malignant cellular identity, and therapeutic resistance ^27,31,34–36^. Genetic depletion of NSD2 reduces H3K36me2 levels and suppresses tumor growth in vivo, whereas its upregulation promotes invasion and metastasis in prostate cancer ^37,38^. Despite these established oncogenic functions, whether and how NSD2 contributes to the cellular plasticity in GBM remain unknown.

The establishment and maintenance of cellular identity require coordinated activities of distinct classes of epigenetic regulators. While histone-modifying enzymes establish chromatin landscapes, epigenetic readers interpret chromatin-associated signals and facilitate transcriptional responses. The bromodomain and extraterminal domain (BET) family of proteins, comprising BRD2, BRD3, BRD4, and BRDT, recognizes acetylated chromatin and promotes oncogenic transcription ^39–42^. BRD2 and BRD4 are overexpressed in GBM ^43^ and can cooperate with inflammatory signaling pathways, including NF-κB, to activate transcriptional programs associated with aggressive tumor phenotypes. Although BET proteins have been implicated in epithelial-mesenchymal transition (EMT) across multiple cancer types ^44,45^, their contributions to MES identity and adaptive cellular plasticity in GBM remain incompletely understood.

Here, we identify a previously unrecognized epigenetic partnership between NSD2 and BRD2 that sustains mesenchymal transcriptional identity and malignant fitness in GBM. Integrative single-nucleus and patient transcriptomic analyses identify a proliferative neural progenitor/mesenchymal (NPC/MES) hybrid state associated with elevated NSD2 and BRD2 expression and unfavorable clinical outcomes. Unbiased functional genetic screens independently identify NSD2 and BRD2 as preferential epigenetic dependencies in GBM. Mechanistically, NSD2 and BRD2 physically associate, extensively co-occupy genomic regulatory regions, and cooperatively maintain chromatin accessibility and mesenchymal transcription. Unexpectedly, NSD2 also sustains BRD2 protein stability by limiting its ubiquitin-mediated proteasomal degradation, revealing a regulatory hierarchy underlying their functional cooperation. Genetic disruption of either regulator compromises mesenchymal transcriptional programs, suppresses tumor growth, and prolongs survival in vivo. Collectively, our findings uncover a cooperative epigenetic mechanism linking malignant cellular identity to tumor fitness and nominate the NSD2-BRD2 axis as a promising therapeutic vulnerability in GBM. Rather than targeting individual malignant populations defined by transient transcriptional identities, disrupting the epigenetic machinery that sustains aggressive cellular states may offer a more effective strategy to constrain tumor plasticity and overcome therapeutic resistance.

## Results

### *NSD2* is preferentially expressed in a proliferative NPC/MES hybrid state in GBM

Given the emerging role of epigenetic regulation in cancer cell identity and plasticity ^16–18^, we sought to identify malignant cellular states associated with GBM aggressiveness and uncover epigenetic regulators that sustain these states. We analyzed single-nucleus RNA sequencing (snRNA-seq) data from the GBM-Space atlas using previously established cell-state annotations ^46^ based on the Neftel framework ^6^. UMAP visualization resolved nine malignant transcriptional states, including astrocyte-like (AC), mesenchymal-like (MES), oligodendrocyte progenitor-like (OPC), two neural progenitor-like states (NPC1 and NPC2), and four hybrid states (AC/MES, NPC1/OPC, NPC/MES, and OPC/NPC2) (**Fig. 1A**). These states exhibited distinct transcriptional signatures, with AC, MES, and OPC cells preferentially expressing their respective canonical markers, including *GFAP* and *SLC1A3*, *CHI3L1* and *VEGFA*, and *PDGFRA*. Functional enrichment analysis further distinguished lineage-associated astrocytic, neuronal, and oligodendrocytic differentiation programs, together with hypoxia, wound healing, and proliferation (**Fig. 1B**). Consistently, analysis of broader state-associated gene sets revealed coherent expression patterns and corresponding functional properties (**Fig. S1A**). Notably, MES-associated genes, including *ADM* and *NDRG1*, were enriched for hypoxia responses, whereas NPC1-associated genes, including *CENPF* and *MKI67*, were predominantly associated with nuclear division and chromosome segregation. In contrast, NPC2-associated genes were enriched for neuronal projection development and axonogenesis. These analyses highlight the extensive transcriptional and functional heterogeneity of malignant cells in GBM.

**Fig. 1.**
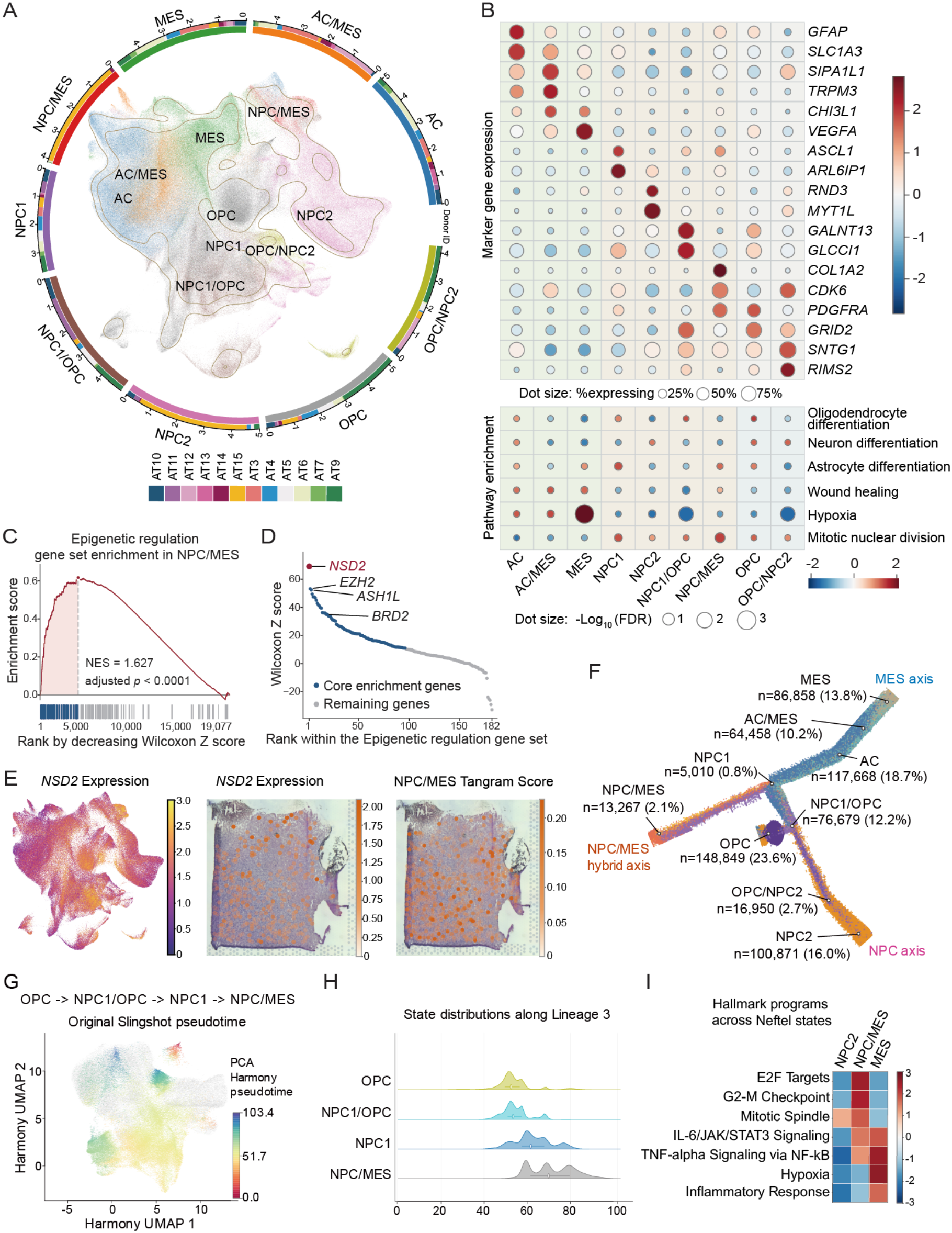
*NSD2* expression and transcriptional programs across malignant cell states in GBM. (A) UMAP of malignant nuclei colored by donors, with Neftel-like state annotations. The surrounding tracks show the state and donor composition of each region. (B) Marker gene expression (upper) and enrichment of selected biological processes (lower) across Neftel-like states. In the upper dot plot, dot size indicates the percentage of cells expressing each gene, and color indicates relative expression. In the lower dot plot, dot size represents -Log_10_ (FDR), and color indicates the relative enrichment score. (C) GSEA showing significant enrichment of a set of 182 epigenetic regulators in NPC/MES cells (NES = 1.627, BH-adjusted *p* < 0.0001). (D) Ranking of 182 epigenetic regulators based on Wilcoxon Z scores for differential expression between NPC/MES cells and the remaining malignant cells. Leading-edge genes are shown in blue and the remaining genes in gray. *NSD2* ranked first among the 182 epigenetic regulators and is highlighted in red. (E) UMAP showing *NSD2* expression across malignant nuclei (left). Spatial distributions of *NSD2* expression (middle) and Tangram mapping scores for the NPC/MES state (right) are shown on the same GBM tissue section. (F) OPC-centered three-axis representation of malignant-state organization, comprising the MES, NPC, and NPC/MES hybrid axes. Labels indicate the number and percentage of malignant nuclei assigned to each Neftel-like state. (G) Slingshot-inferred pseudotime for Lineage 3 projected onto the Harmony UMAP. The lineage was rooted in OPC and followed the inferred ordering OPC, NPC1/OPC, NPC1, NPC/MES. Cells assigned to the lineage are colored by pseudotime. (H) Density distributions of OPC, NPC1/OPC, NPC1, and NPC/MES cells along Lineage 3 pseudotime. (I) Relative activities of selected Hallmark programs across NPC2, NPC/MES, and MES states.

To identify malignant states potentially governed by distinct epigenetic mechanisms, we examined the enrichment of chromatin-associated regulatory programs across the nine states. Gene sets associated with chromatin organization, chromatin remodeling, and epigenetic gene regulation were most prominently enriched in NPC1 and NPC/MES cells, with NPC/MES uniquely exhibiting significant enrichment of histone-modifying activity. Notably, NPC/MES cells also exhibited the highest median inferred copy number variation (CNV) signal and the second-highest proportion of proliferating cells, following NPC1 (**Fig. S1B**). The convergence of these epigenetic and malignancy-associated features prompted us to investigate epigenetic regulators preferentially associated with the NPC/MES state. Gene set enrichment analysis (GSEA) revealed significant enrichment of a curated set of 182 epigenetic regulators in NPC/MES cells relative to the remaining malignant populations (NES = 1.627, adjusted *p* < 0.0001; **Fig. 1C**). Strikingly, NSD2 emerged as the top-ranked candidate, with a Wilcoxon Z score of 69.09 (**Fig. 1D**). Among nuclei with detectable *NSD2* transcripts, *NSD2* expression was preferentially elevated in NPC/MES cells (**Fig. S1C**). Consistent with this observation, spatial transcriptomic analysis revealed spatial concordance between *NSD2* expression and regions with high NPC/MES mapping scores inferred by Tangram (**Fig. 1E**).

We next characterized the transcriptional identity of this *NSD2*-enriched hybrid population. NPC/MES cells expressed both extracellular matrix (ECM)- and proliferation-associated genes, including *COL1A2* and *CDK6*. Comparative analysis of canonical NPC, MES injury/ECM, MES hypoxia, and candidate hybrid markers further revealed a distinctive transcriptional signature characterized by elevated expression of *COL1A2*, *DLX1*, and *FOXG1* (**Fig. S1D**). To determine whether neural progenitor and mesenchymal programs coexisted within individual malignant cells, we examined the distribution of NPC and MES program scores across NPC1, NPC2, NPC/MES, and MES populations. Whereas NPC2 and MES cells preferentially exhibited their respective transcriptional programs, NPC/MES cells occupied a transcriptional landscape overlapping with MES cells while retaining distinct neural progenitor-associated features, positioning this population within a continuum of neural progenitor and mesenchymal identities (**Fig. S1E, F**). Importantly, comparative analysis of doublet scores, transcript counts, detected gene numbers, mitochondrial transcript fractions, inferred CNV signals, and correlation scores revealed no systematic quality-control abnormalities in NPC/MES cells relative to NPC1, NPC2, and MES populations, arguing against technical artifacts as the primary explanation for this hybrid population (**Fig. S1G-L**).

To investigate the potential developmental relationships underlying the NPC/MES state, we performed Slingshot trajectory inference. Using OPC as the root state, we identified three major trajectories terminating in MES, NPC2, and NPC/MES states (**Fig. 1F**). Comparison of unconstrained and OPC-rooted models revealed consistent connectivity among major malignant states, particularly between NPC1 and NPC/MES (**Fig. S2A, B**). The NPC/MES-associated trajectory followed a sequential ordering from OPC through NPC1/OPC and NPC1 to NPC/MES, with the NPC/MES populations occupying progressively later pseudotime positions (**Fig. 1G, H**). To examine whether these transcriptional states were genetically segregated or coexisted within shared clonal backgrounds, we analyzed the CNV-inferred clonal architecture of tumor AT15. Three inferred clones exhibited shared broad chromosomal alterations alongside region-specific differences. Notably, each clone contained OPC, NPC1/OPC, and NPC/MES cells, albeit at varying proportions (**Fig. S2C**). The coexistence of distinct transcriptional populations within shared CNV-defined clonal backgrounds supports a contribution of non-genetic mechanisms to malignant cellular heterogeneity.

We subsequently examined the relationship between *NSD2* expression and transcriptional reprogramming along the inferred NPC/MES trajectory. Both *NSD2* expression and the proportion of *NSD2*-expressing cells progressively increased toward the NPC/MES endpoint (**Fig. S2D**, **E**). This increase coincided with elevated NPC program scores and an overall decline in OPC-associated transcriptional activity (**Fig. S2F, G**), accompanied by progressive enrichment of both Hallmark EMT-like and Verhaak GBM MES signatures during later pseudotime (**Fig. S2H, I**). Thus, progressive elevation of *NSD2* expression accompanied the coordinated acquisition of neural progenitor and mesenchymal transcriptional features along the inferred trajectory toward the NPC/MES state, implicating NSD2 as a candidate epigenetic regulator of this hybrid malignant identity.

Finally, to define the functional properties that distinguish NPC/MES from conventional neural progenitor and mesenchymal states, we compared pathway activities across malignant populations. Relative to NPC2 and MES cells, NPC/MES cells exhibited elevated E2F target, G2/M checkpoint, and mitotic spindle signatures, indicative of a prominent proliferative phenotype. NPC/MES cells also displayed increased IL6-JAK-STAT3 and TNF-NF-κB signaling relative to NPC2 cells, whereas hypoxia and inflammatory response programs were most pronounced in conventional MES cells (**Fig. 1I**). Collectively, these analyses identify a *NSD2*-enriched NPC/MES hybrid state that integrates neural progenitor identity, robust proliferative activity, and mesenchymal transcriptional features, raising the possibility that NSD2 links malignant cellular identity to GBM fitness.

### NSD2 is an epigenetic dependency in GBM

The preferential expression of *NSD2* in the proliferative NPC/MES hybrid state prompted us to investigate whether NSD2 represents a functional dependency in GBM. Comprehensive genomic profiling by The Cancer Genome Atlas (TCGA) has revealed a relatively low mutational burden in GBM compared with many other human cancers ^47,48^. Together with emerging evidence that epigenetic mechanisms establish and sustain malignant transcriptional programs ^6,8,49,50^, these observations suggest that GBM may be particularly reliant on epigenetic regulators to maintain its malignant phenotype. Identifying such dependencies could therefore reveal therapeutic vulnerabilities beyond those defined by recurrent genetic alterations. To systematically identify epigenetic dependencies in GBM, we performed unbiased, domain-focused CRISPR screens across eight Cas9-expressing human GBM cell lines and 23 non-GBM cancer cell lines with diverse genetic backgrounds, using a library of 1,390 sgRNAs targeting functional domains of major epigenetic writers, readers, and erasers (**Fig. S3A**) ^50–52^. The effects of individual sgRNAs on cellular fitness were assessed by sequencing-based quantification of sgRNA abundance over 14 population doublings, with domain-level dependencies determined by averaging the depletion scores of six sgRNAs targeting each domain. Positive and negative controls confirmed the robustness of the screening approach. As expected, several chromatin regulators, including TIP60 and BRD4, exhibited broad essentiality across cancer types. Ranking epigenetic regulators according to their preferential essentiality in GBM identified NSD2 as one of the top GBM-selective dependencies across diverse molecular and histological subtypes ^4,53,54^, a vulnerability not prominently captured by conventional genome-wide CRISPR screens targeting predominantly 5′ coding regions ^43,55^ (**Fig. 2A**). Additional GBM-associated dependencies included BRD2, BRD8, and EHMT1/2, consistent with their previously reported roles in glioma ^43,50,56,57^. Together with the preferential expression of *NSD2* in the proliferative NPC/MES hybrid state, these findings nominate NSD2 as a unique epigenetic dependency potentially linking malignant cellular identity to GBM fitness.

**Fig. 2.**
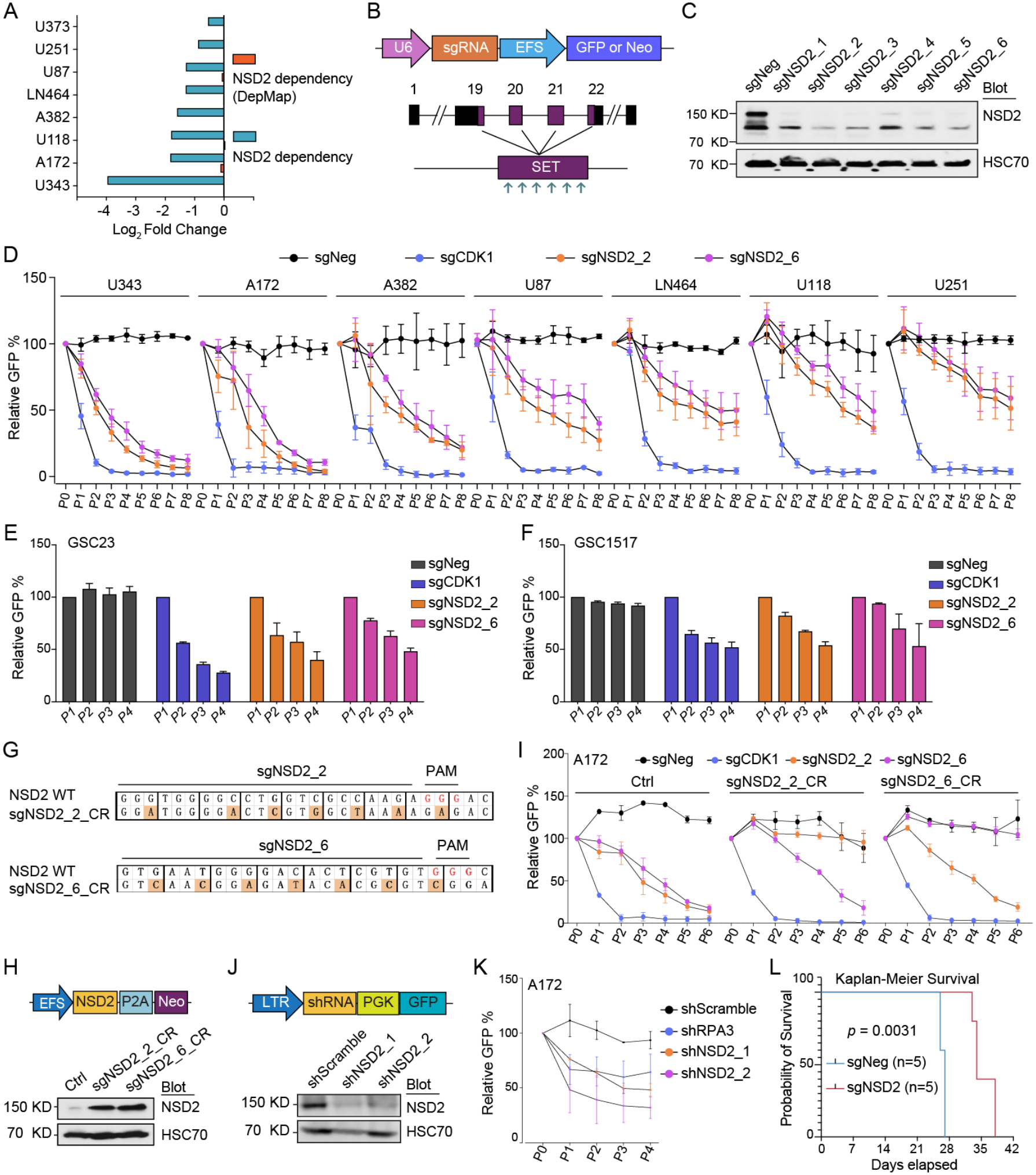
NSD2 is an epigenetic vulnerability in GBM. (A) The Log_2_ fold change of sgRNA abundance in the indicated panel of GBM cell lines ranked by NSD2-dependency in both genome-wide DepMap and epigenetic regulator domain-focused CRISPR screens. (B) Schematic showing sgRNAs used in this study targeting NSD2 exons encoding the SET domain. (C) Western blots showing NSD2 depletion by independent sgRNAs in (B) (sgNSD2_1/2/3/4/5/6). sgNeg is a negative control. HSC70 serves as a loading control. (D-F) Cellular competition-based GFP dropout assays of sgNeg, sgCDK1, sgNSD2_2/6 in the indicated panel of patient-derived GBM cell lines (D) and GBM stem cells (E, F). A GFP reporter is linked to sgRNA expression, and the percentage of independent replicates (normalized to P0, n=3 biologically independent samples) was shown as the mean ± S.D. at the indicated time points. P0 refers to day 3 post-infection. (G) Design of CRISPR-resistant NSD2 cDNAs against sgNSD2_2 (sgNSD2_2_CR) or sgNSD2_6 (sgNSD2_6_CR). (H) Western blots showing overexpression of CRISPR-resistant NSD2 cDNAs (sgNSD2_2_CR and sgNSD2_6_CR) in GBM cells with empty vector as control (Ctrl). (I) Cellular competition-based GFP dropout assays of sgNeg, sgCDK1, sgNSD2_2, and sgNSD2_6 in indicated GBM cells expressing Ctrl or CRISPR-resistant NSD2 cDNAs (sgNSD2_2_CR or sgNSD2_6_CR). Plotted is the mean ± S.D. (normalized to P0, n=3 biologically independent samples). (J) Western blots showing NSD2 knockdown in GBM cells transduced with two individual shRNAs targeting NSD2 (shNSD2_1/2). (K) GFP dropout assays of shNSD2_1/2, with shScramble as a negative control and shRPA3 as a positive control. A GFP reporter is linked to sgRNA expression. Plotted is the mean ± S.D. (normalized to P0, n=3 biologically independent samples). (L) Kaplan-Meier plot of mice that had been orthotopically transplanted with U87 cells expressing sgNeg or sgNSD2 into the brains of recipient mice. *p* value was calculated by Log-rank (Mantel-Cox) test.

### NSD2 maintains GBM proliferation both ex vivo and in vivo

To validate NSD2 dependency identified by our CRISPR screens, we individually tested all six sgRNAs targeting *NSD2* and confirmed their efficiency in depleting NSD2 protein (**Fig. 2B, C**). Two independent sgRNAs, sgNSD2_2 and sgNSD2_6, were selected for subsequent functional studies. Genetic ablation of NSD2 using either sgRNA markedly impaired cellular fitness across a panel of GBM cell lines (**Fig. 2D**). Consistently, NSD2 depletion significantly impaired proliferation in patient-derived GBM stem cell cultures, including GSC23 and GSC1517 cells (**Fig. 2E, F**). In contrast, sgRNAs targeting intronic regions of *NSD2* had no detectable effect on the growth of two NSD2-sensitive GBM cell lines (**Fig. S3B-D**), arguing against nonspecific toxicity associated with CRISPR-induced DNA double-strand breaks. To further establish the on-target nature of this dependency, we generated CRISPR-resistant NSD2 cDNAs, sgNSD2_2_CR and sgNSD2_6_CR, harboring synonymous mutations that confer resistance to their corresponding sgRNAs (**Fig. 2G, Fig. S3E**). Re-expression of CRISPR-resistant NSD2 fully rescued the growth defects induced by endogenous NSD2 depletion in all three GBM cell lines tested (**Fig. 2H, I, Fig. S3F, G**). Moreover, RNA interference-mediated downregulation of NSD2 using two independent shRNAs recapitulated the growth-inhibitory phenotype observed upon CRISPR-mediated NSD2 ablation (**Fig. 2J, K, Fig. S3H**). These complementary genetic approaches establish NSD2 depletion as the underlying cause of the observed proliferative defects. To determine whether NSD2 is required for GBM growth in vivo, we established an AkaLuc-based orthotopic xenograft model that enables sensitive, longitudinal monitoring of intracranial tumor growth through the intact skull of live mice ^50,58^. Whereas control AkaLuc-expressing U87 GBM cells formed robust intracranial tumors in immunodeficient mice, NSD2-depleted cells exhibited markedly impaired tumor growth, resulting in significantly prolonged survival of recipient mice (**Fig. 2L**). Collectively, these findings establish NSD2 as a unique epigenetic dependency required for GBM proliferation ex vivo and tumor growth in vivo. Given its preferential expression in the proliferative NPC/MES hybrid state, we next investigated whether NSD2 sustains GBM fitness by maintaining the transcriptional and epigenetic programs underlying this malignant cellular identity.

### NSD2 sustains mesenchymal and proliferation-associated transcriptional programs in GBM

To determine whether NSD2 sustains GBM fitness by maintaining the transcriptional programs underlying the NPC/MES hybrid state, we first used GenKI ^59^ to simulate NSD2 depletion within a gene regulatory network inferred from NPC/MES nuclei in the GBM-Space atlas (**Fig. 3A**). Genes exhibiting high predicted sensitivity to NSD2 perturbation included mesenchymal and ECM-associated markers, such as *SERPINE1*, *CD44*, and *COL1A2*, as well as the neural progenitor marker *SOX2*. Among malignant cell-state signatures, NPC/MES exhibited the strongest enrichment among highly ranked genes, followed by MES, NPC2, and NPC1. Notably, the NPC/MES signature remained significantly enriched even after excluding markers shared with the other three states (**Fig. S4A**), suggesting that NSD2 regulates transcriptional features intrinsic to this hybrid state. To experimentally validate these predictions and establish the directionality of the transcriptional response, we performed RNA sequencing (RNA-seq) in A382 and GSC23 cells following CRISPR-mediated NSD2 depletion using sgNSD2_6. Integration of computational and experimental perturbation datasets revealed substantial convergence between pathways predicted to be sensitive to NSD2 perturbation and those suppressed following experimental NSD2 depletion in both GBM models (**Fig. 3B**). Notably, these pathways prominently included collagen biosynthesis, cell-substrate adhesion, and epithelial-mesenchymal transition. Consistently, *VIM* and *COL1A1* were significantly downregulated in both models (FDR < 0.05), with *COL1A1* exhibiting Log_2_ fold changes of −0.81 and −1.02 in A382 and GSC23 cells, respectively (**Fig. S4B**).

**Fig. 3.**
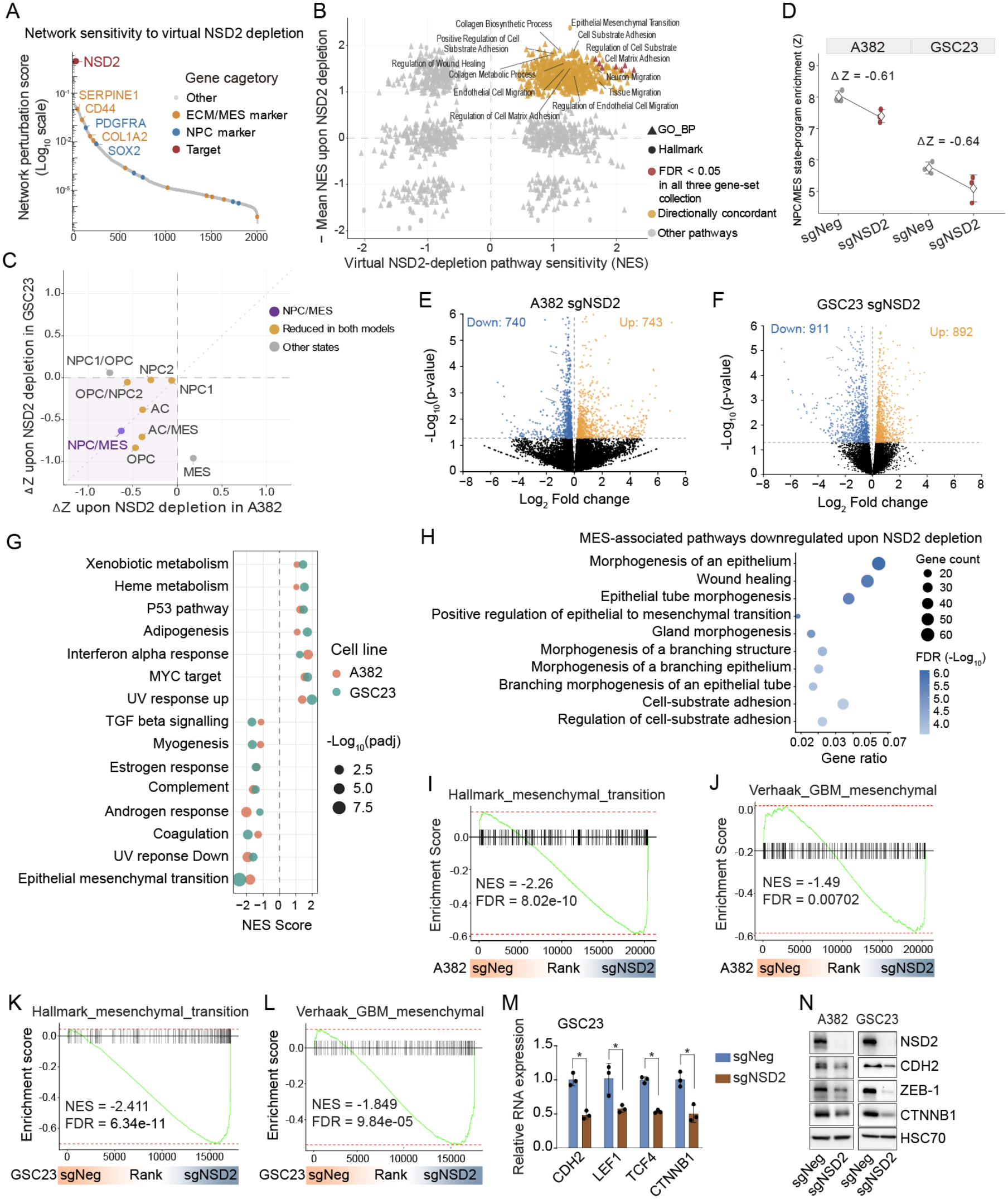
NSD2 loss impairs the MES programs in GBM. (A) Genes ranked by network perturbation score following virtual NSD2 depletion. Scores are displayed on a logarithmic scale. NSD2, selected ECM/MES-associated markers, and NPC-associated markers are highlighted in red, orange, and blue, respectively; other genes are shown in gray. (B) Comparison of pathway sensitivity to virtual NSD2 depletion and pathway suppression following experimental NSD2 depletion in A382 and GSC23 cells. The x-axis indicates virtual perturbation sensitivity (NES), and the y-axis indicates experimental pathway suppression, with higher values indicating greater sensitivity and stronger suppression, respectively. Triangles and circles represent GO Biological Process and Hallmark gene sets, respectively. Gold and red points highlight pathways enriched among genes sensitive to virtual depletion and downregulated in both cell lines; red points additionally meet FDR ≤ 0.05 in all three analyses. Other pathways are shown in gray. Selected extracellular matrix and mesenchymal associated pathways are labeled. (C) Changes in Neftel-state enrichment following NSD2 depletion in A382 and GSC23 cells. Each point represents a cell state, with the x- and y-axes showing changes in enrichment scores in A382 and GSC23, respectively. NPC/MES is highlighted in purple, other states with reduced enrichment in both cell lines in gold, and remaining states in gray. (D) NPC/MES state enrichment scores in control and NSD2-depleted A382 and GSC23 cells. The change in mean enrichment score is indicated for each cell line. (E, F) Volcano plot of differentially expressed genes upon NSD2 depletion. Fold change was calculated by comparing sgRNA targeting NSD2 (sgNSD2_6) to sgNeg and averaging fold changes of three biological replicates. (G) Gene ontology analyses of both up- and down-regulated gene signatures enriched following NSD2 depletion in A382 and GSC23 GBM cells. (H) Gene ontology analyses depicting MES-associated pathways enriched following NSD2 depletion in GBM cells. (I-L) GSEA plots showing enrichment of MES signatures following NSD2 depletion. (M) RT-qPCR assays detecting transcriptional levels of MES-related genes upon NSD2 depletion in GSC23 cells. Plotted is the mean ± S.D. (n=3 biologically independent samples; normalized to *GAPDH*). *p* values were calculated using two-tailed unpaired Student’s t-tests. (N) Western blots showing expression levels of indicated proteins in control (sgNeg) and NSD2 depleted (sgNSD2) GBM cells. HSC70 serves as loading control.

To further determine whether NSD2 depletion preferentially disrupts the NPC/MES hybrid transcriptional program, we assessed the enrichment of nine malignant cell-state signatures derived from the GBM-Space atlas in the RNA-seq profiles of A382 and GSC23 cells. Both models exhibited enrichment of multiple malignant state signatures, including MES, NPC1, and NPC/MES, with consistently reduced NPC/MES enrichment following NSD2 depletion (**Fig. S4C**). Comparative analysis of changes in state enrichment scores (ΔZ) confirmed suppression of the NPC/MES program in both models (**Fig. 3C**), with reductions of 0.61 and 0.64 Z-score units in A382 and GSC23 cells, respectively (**Fig. 3D**). These findings demonstrate that experimental NSD2 depletion recapitulates key transcriptional consequences predicted by computational perturbation of NSD2 within the NPC/MES hybrid state, establishing A382 and GSC23 as relevant experimental models for investigating NSD2-dependent transcriptional regulation.

At the genome-wide level, NSD2 depletion induced extensive transcriptional reprogramming, with 743 and 892 genes significantly upregulated and 740 and 911 genes significantly downregulated in A382 and GSC23 cells, respectively (**Fig. 3E, F**). Notably, GSEA revealed pronounced suppression of mesenchymal and proliferation-associated transcriptional programs (**Fig. 3G-L, S4D, S4E**), consistent with the defining functional properties of the NPC/MES hybrid state. Downregulation of representative mesenchymal markers, including *ZEB-1*, *CDH2*, and *CTNNB1*, was independently validated at the protein and transcript levels by western blotting and quantitative PCR (qPCR) (**Fig. 3M, N**).

Together, these complementary computational and experimental analyses identify NSD2 as a critical epigenetic regulator of the transcriptional programs associated with the NPC/MES hybrid state. By sustaining both mesenchymal and proliferation-associated programs, NSD2 links aggressive malignant cellular identity to GBM fitness.

### NSD2 sustains mesenchymal transcription by maintaining local chromatin accessibility

To determine whether NSD2 sustains mesenchymal transcription through direct chromatin regulation, we first characterized its genome-wide chromatin occupancy in GBM cells. Because available antibodies against endogenous NSD2 were unsuitable for chromatin profiling, we generated CRISPR-resistant NSD2 constructs harboring either an N- or C-terminal Flag tag (**Fig. 4A**). Both constructs fully rescued the proliferative defects induced by endogenous NSD2 depletion, confirming that Flag-tagged NSD2 retained its biological functionality (**Fig. 4B**). We subsequently performed CUT&Tag using an anti-Flag antibody to profile genome-wide NSD2 occupancy in A382 cells expressing N-terminally Flag-tagged NSD2 (**Fig. 4C, D**). Independent biological replicates revealed highly reproducible NSD2 occupancy across the genome, with approximately 26.6% of NSD2 peaks localized to promoter regions and the remainder distributed across distal genomic regions. NSD2-bound regions were enriched for active chromatin marks, including H3K4me3 and H3K27ac, consistent with a potential role for NSD2 in transcriptional activation (**Fig. 4E**). Importantly, functional enrichment analysis of genes associated with NSD2-bound regions revealed a strong enrichment of mesenchymal-associated pathways, suggesting that NSD2 may directly regulate components of the mesenchymal transcriptional network (**Fig. 4F**).

**Fig. 4.**
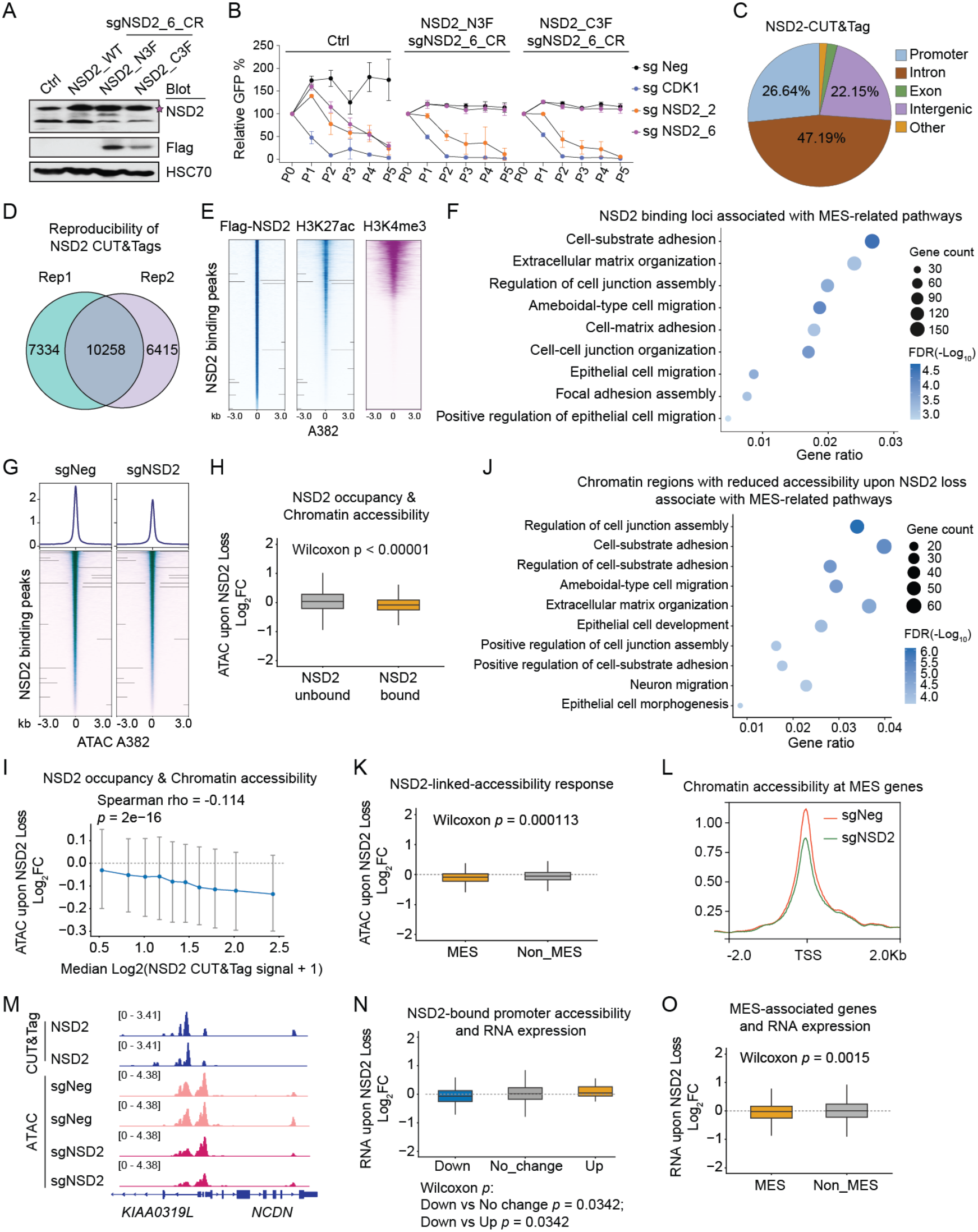
NSD2 directly regulates MES genes in GBM. (A) Western blots showing expression of NSD2 in control (Ctrl), CRISPR-resistant (sgNSD2_6_CR) wild-type (NSD2_WT), N- and C-terminus 3xFlag-tagged (NSD2_N3F and NSD2_C3F, respectively) NSD2-expressing A172 cells. HSC70 serves as loading control. (B) Cellular competition-based GFP dropout assays of sgNeg, sgCDK1, sgNSD2_2, and sgNSD2_6 in indicated GBM cells expressing Ctrl or 3xFlag tagged CRISPR-resistant NSD2 cDNAs (NSD2_N3F_sgNSD2_6_CR or NSD2_C3F_sgNSD2_6_CR). Plotted is the mean ± S.D. (normalized to P0, n=3 biologically independent samples). (C) Pie chart showing genomic distribution of high-confidence NSD2 peaks identified by CUT&Tag profiling in A382 cells. (D) Venn diagram showing the overlap of high-confidence NSD2 peaks identified by CUT&Tag profiling of two independent biological replicates. (E) Density plots showing NSD2 and active histone mark (H3K27ac and H3K4me3) enrichment surrounding the summit of high-confidence NSD2 peaks in A382 cells, ranked by NSD2 peak intensity. (F) Gene ontology analyses showing enrichment of NSD2-bound loci/genes that are associated with MES-related pathways. (G) Density plots showing chromatin accessibility at NSD2-bound regions following NSD2 depletion (sgNSD2) compared with control (sgNeg). (H) Box-and-whisker plots showing changes in chromatin accessibility (Log_2_ fold change in ATAC-seq signal) at NSD2-unbound and NSD2-bound regions following NSD2 depletion. The *p* value was determined using the Wilcoxon test. (I) Decile-binned line plot showing the relationship between NSD2 occupancy (median Log_2_-transformed NSD2 CUT&Tag signal + 1) and changes in chromatin accessibility (Log_2_ fold change in ATAC-seq signal) following NSD2 depletion. NSD2-bound peaks were grouped into deciles based on NSD2 occupancy. Error bars indicate the interquartile range (IQR). Correlation was assessed using Spearman’s rank correlation test (ρ = −0.114). (J) Gene ontology analyses showing enrichment of chromatin regions with reduced chromatin accessibility following NSD2 loss that are associated with MES-related pathways. (K) Box-and-whisker plots comparing changes in chromatin accessibility (Log_2_ fold change in ATAC-seq signal) at NSD2-bound regions associated with MES and non-MES genes following NSD2 depletion. NSD2-bound promoter peaks were preferentially assigned to genes; otherwise, distal peaks were assigned to the nearest TSS. The *p* value was determined using the Wilcoxon test. (L) Metaplots depicting chromatin accessibility at MES gene loci following NSD2 depletion (sgNSD2) compared with control (sgNeg). (M) Gene tracks depicting occupancy of NSD2 and chromatin accessibility by ATAC-seq in control (sgNeg), and NSD2-depleted A382 GBM cells. (N) Box-and-whisker plots showing changes in gene expression (Log_2_ fold change in RNA-seq signal) following NSD2 depletion in A382 cells, stratified by decreased, unchanged, or increased chromatin accessibility at NSD2-bound promoters (TSS ± 2 kb). *p* values were determined using the Wilcoxon test with Benjamini-Hochberg correction. (O) Box-and-whisker plots comparing transcriptional changes (Log_2_ fold change in RNA-seq signal) of MES-functional and non-MES genes following NSD2 depletion in A382 cells. The *p* value was determined using the Wilcoxon test.

To determine whether NSD2 regulates mesenchymal transcription by modulating local chromatin accessibility, we performed ATAC-seq following NSD2 depletion. Loss of NSD2 preferentially reduced chromatin accessibility at NSD2-bound loci compared with unbound regions (**Fig. 4G, H**). Moreover, the magnitude of accessibility loss positively correlated with the strength of NSD2 occupancy, supporting a direct contribution of NSD2 to the maintenance of local chromatin accessibility (**Fig. 4I**). Functional enrichment analysis further revealed that genes associated with NSD2-bound regions exhibiting reduced accessibility were preferentially involved in mesenchymal -related pathways (**Fig. 4J**). Consistent with this observation, MES-associated gene loci exhibited a significantly greater reduction in chromatin accessibility than non-MES gene loci following NSD2 depletion (**Fig. 4K, L**). Representative genome browser tracks illustrated this relationship at the *NCDN* locus, where NSD2 occupancy coincided with a marked loss of chromatin accessibility upon NSD2 depletion (**Fig. 4M**). To establish the transcriptional consequences of NSD2-mediated chromatin regulation, we integrated genome-wide NSD2 occupancy, chromatin accessibility, and gene expression datasets. Although genes associated with NSD2-bound regions exhibited heterogeneous transcriptional responses to NSD2 depletion, encompassing upregulated, unchanged, and downregulated expression, MES-associated genes were preferentially downregulated (**Fig. 4N, O**). Thus, NSD2 occupancy does not universally confer transcriptional activation but is particularly important for sustaining the expression of a subset of mesenchymal genes.

Collectively, these findings establish a mechanistic link between NSD2 chromatin occupancy, local chromatin accessibility, and mesenchymal gene expression. Rather than merely serving as a marker of mesenchymal-associated cellular states, NSD2 functions as an epigenetic regulator that sustains a permissive chromatin landscape for mesenchymal transcription in GBM.

### Proximity interactome profiling identifies BRD2 as a candidate functional partner of NSD2

Having established NSD2 as a critical epigenetic regulator of mesenchymal transcription in GBM, we next sought to identify molecular partners through which NSD2 sustains the mesenchymal chromatin landscape. To systematically characterize the NSD2 interactome, including transient or weakly associated proteins that may escape detection by conventional affinity purification, we employed BioID2-mediated proximity labeling coupled with mass spectrometry (MS). We generated doxycycline-inducible constructs encoding NSD2 fused to BioID2 at either its N- or C-terminus, with BioID2 alone serving as a negative control (**Fig. 5A**). Both fusion proteins were efficiently expressed upon doxycycline induction in U87 GBM cells and generated robust biotinylation signals (**Fig. 5B, C, Fig. S5A, B**). Whereas free BioID2 exhibited widespread cellular distribution, both NSD2 fusion proteins and their associated biotinylation signals were predominantly localized to the nucleus, consistent with the function of NSD2 as a chromatin regulator (**Fig. 5C**). Biotinylated proteins were subsequently affinity-purified using streptavidin beads and subjected to MS analysis (**Fig. 5D, E**). Principal component analysis revealed tight clustering of biological replicates within each experimental condition, demonstrating the reproducibility of the proximity-labeling approach (**Fig. 5F**). Notably, 245 proteins were consistently identified across all three biological replicates of both N- and C-terminally BioID2-tagged NSD2 samples, defining a high-confidence NSD2 proximity interactome (**Fig. S5C**). Gene Ontology (GO) analysis revealed significant enrichment of proteins involved in chromatin organization, epigenetic regulation, and transcriptional control, consistent with the established function of NSD2 (**Fig. 5G, H, Fig. S5D, E**). Among these chromatin regulators, we consistently identified BRD2, BRD3, and BRD4, members of the bromodomain and extraterminal domain (BET) protein family (**Fig. 5I, J**). Given the established roles of BET proteins in chromatin-mediated transcriptional regulation, we next asked whether any of these proteins functionally cooperate with NSD2 to sustain GBM fitness. Integration of the NSD2 proximity interactome with our domain-focused CRISPR screening datasets revealed distinct dependency profiles among these BET family members. Whereas BRD4 exhibited broad essentiality across cancer types and BRD3 did not emerge as a significant dependency, BRD2 displayed a preferential dependency in GBM closely resembling that of NSD2 (**Fig. S3A, S6A**). Intriguingly, recent studies have implicated BRD2 bromodomain activity in maintaining mesenchymal identity, radiation resistance, and tumor aggressiveness in GBM ^56,60^. However, the molecular mechanisms through which BRD2 cooperates with other epigenetic regulators to sustain mesenchymal transcriptional programs remain poorly understood. These findings prompted us to investigate whether NSD2 and BRD2 constitute a cooperative epigenetic regulatory axis that sustains mesenchymal identity and malignant fitness in GBM.

**Fig. 5.**
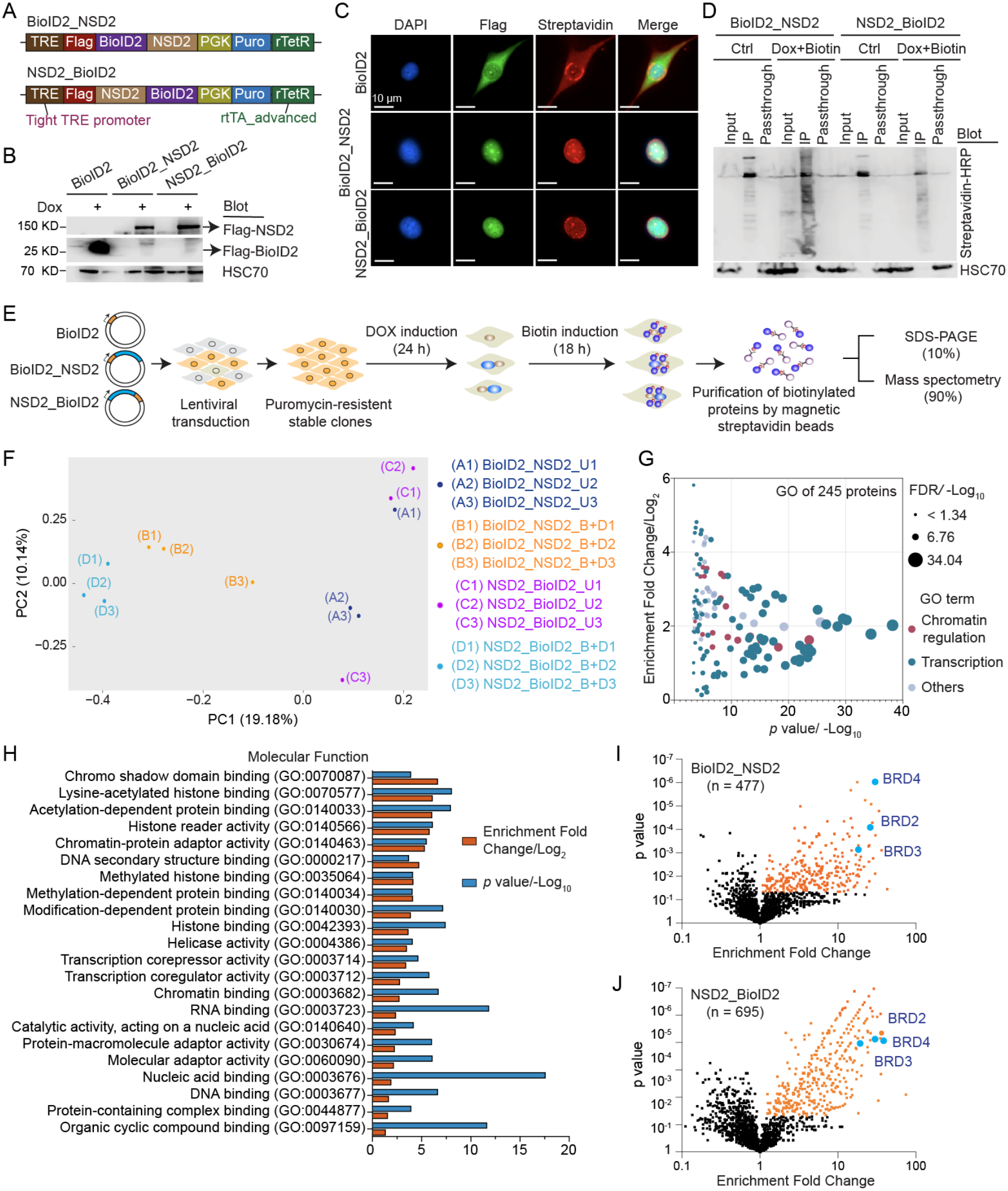
Mapping the NSD2 interactome by BioID2-mediated proximity labeling and mass spectrometry. (A) Schematic representation of doxycycline-inducible constructs encoding NSD2 fused to BioID2 at either its N-terminus (BioID2_NSD2) or C-terminus (NSD2_BioID2) for proximity labeling and mass spectrometry-based interactome profiling. Both constructs contain an N-terminal Flag tag. TRE: Tetracycline response element promoter. PGK: Phosphoglycerate kinase promoter. Puro: Puromycin resistance. rTetR: Reverse tetracycline repressor. rtTA-Advanced: Reverse tetracycline-controlled transactivator, Advanced version. (B) Western blots confirming expression of Flag-tagged BioID2, BioID2_NSD2, and NSD2_BioID2 in U87 GBM cells. HSC70 serves as loading control. (C) Representative immunofluorescence images showing the subcellular localization of Flag-tagged BioID2, BioID2_NSD2, and NSD2_BioID2 (green) and biotinylated proteins detected by fluorescent streptavidin (red). Nuclei were counterstained with DAPI (blue). Scale bars, 10 μm. (D) Western blot analysis of biotinylated proteins in input, affinity-enriched (IP), and flow-through fractions from cells expressing BioID2_NSD2 or NSD2_BioID2, with or without doxycycline and biotin treatment (Dox+Biotin). Biotinylated proteins were detected using HRP-conjugated streptavidin. HSC70 served as a loading control for the input and flow-through fractions. (E) Schematic workflow of BioID2-mediated proximity labeling and mass spectrometry for NSD2 interactome profiling. Cells were lentivirally transduced with BioID2, BioID2_NSD2, or NSD2_BioID2 constructs and selected with puromycin. Following doxycycline induction for 24 h and biotin labeling for 18 h, biotinylated proteins were affinity-purified using magnetic streptavidin beads. Ten percent of the purified proteins were subjected to SDS-PAGE analysis, and the remaining 90% were analyzed by mass spectrometry.(F) Principal component analysis (PCA) of mass spectrometry-based proteomic profiles from four experimental groups BioID2_NSD2 untreated (BioID2_NSD2_U; A1-3), BioID2_NSD2 treated with doxycycline and biotin (BioID2_NSD2_B+D; B1-3), NSD2_BioID2 untreated (NSD2_BioID2_U; C1-2), and NSD2_BioID2 treated with doxycycline and biotin (NSD2_BioID2_ B+D; D1-3), each comprising three replicates. PC1 and PC2 explain 19.18% and 10.14% of the total variance, respectively. Each dot represents an individual sample, with colors indicating experimental groups. (G) Bubble plot showing Gene Ontology (GO) enrichment analysis of 245 proteins identified by BioID2-mediated proximity labeling and mass spectrometry. The x-axis indicates -Log_10_ (*p* value), and the y-axis indicates Log_2_-transformed enrichment fold change. Bubble size represents -Log_10_ (FDR), and colors denote functional categories. (H) Gene Ontology (GO) molecular function enrichment analysis of NSD2-associated proteins identified by BioID2-mediated proximity labeling and mass spectrometry. Enriched GO terms are ranked by Log_2_-transformed enrichment fold change (orange), with corresponding statistical significance expressed as -Log_10_ (*p* value) (blue). (I, J) Volcano plots showing protein enrichment in the NSD2 proximity interactome in (F). Each dot represents an individual protein, plotted according to its enrichment fold change and corresponding *p* value on logarithmic scales. Significantly enriched proteins are highlighted in orange, with selected candidates highlighted in blue.

### NSD2 and BRD2 cooperatively sustain mesenchymal chromatin accessibility and transcription

Given the proximity association and similar dependency profiles of NSD2 and BRD2, we next investigated whether these two epigenetic regulators converge on common transcriptional and chromatin regulatory networks. To determine the extent of their transcriptional cooperation, we performed RNA-seq following BRD2 depletion in A382 and GSC23 cells (**Fig. 6A, B**). Strikingly, genome-wide transcriptional responses to BRD2 and NSD2 depletion were highly correlated (**Fig. 6B**). Reciprocal GSEA further revealed significant concordance between genes upregulated or downregulated following NSD2 and BRD2 depletion in both A382 and GSC23 cells (**Fig. 6C, D, Fig. S6B-G**). Importantly, functional enrichment analyses demonstrated that BRD2 depletion recapitulated the pronounced suppression of mesenchymal and proliferation-associated transcriptional programs observed following NSD2 loss, indicating that these two epigenetic regulators converge on a common oncogenic transcriptional network (**Fig. 6E-G, Fig. S6H-I**).

**Fig. 6.**
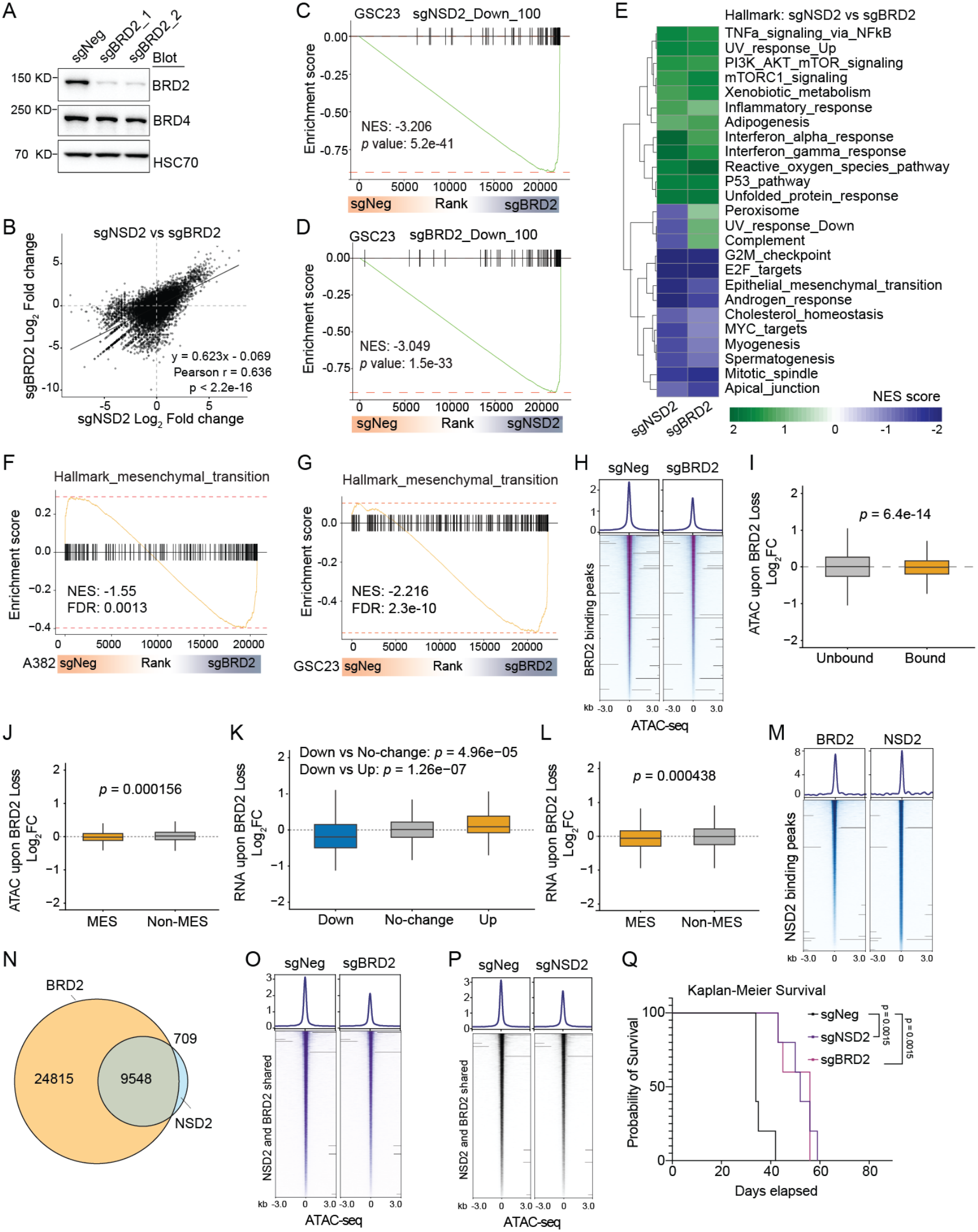
NSD2 and BRD2 co-regulate the MES transcriptional program in GBM. (A) Western blots showing expression of BRD2 in A382 cells expressing control (sgNeg) and two independent sgRNAs targeting BRD2 (sgBRD2_1/2). HSC70 and BRD4 serve as loading controls. (B) Scatter plot showing the correlation of genome-wide transcriptional changes (Log_2_ fold change in RNA-seq signal) following NSD2 (sgNSD2) and BRD2 (sgBRD2) depletion. Each dot represents an individual gene. The solid line indicates the linear regression fit. Pearson’s correlation coefficient and corresponding *p* value are indicated. (C) GSEA plot of down-regulated gene signature upon NSD2 depletion (sgNSD2_Down_100) in BRD2 depleted (sgBRD2) GSC23 cells. (D) GSEA plot of down-regulated gene signature upon BRD2 depletion (sgBRD2_Down_100) in NSD2 depleted (sgNSD2) GSC23 cells. (E) Hierarchically clustered heatmap showing Hallmark gene set enrichment profiles following NSD2 (sgNSD2) and BRD2 (sgBRD2) depletion. Green and blue indicate positive and negative enrichment, respectively. (F, G) GSEA plots of enriched mesenchymal gene set following BRD2 depletion (sgBRD2) in both A382 and GSC23 cells. (H) Metaplots (top) and heatmaps (bottom) showing chromatin accessibility at BRD2 binding peaks (±3 kb from peak centers) following BRD2 depletion (sgBRD2) compared with control (sgNeg). (I) Box-and-whisker plots comparing changes in chromatin accessibility (Log_2_ fold change in ATAC-seq signal) at BRD2-unbound and BRD2-bound regions following BRD2 depletion (sgBRD2) relative to control (sgNeg). The *p* value was determined using the Wilcoxon test. (J) Box-and-whisker plots comparing changes in chromatin accessibility (Log_2_ fold change in ATAC-seq signal) at BRD2-bound regions associated with MES and non-MES genes following BRD2 depletion. BRD2-bound promoter peaks were preferentially assigned to genes; otherwise, distal peaks were assigned to the nearest TSS. The *p* value was determined using the Wilcoxon test. (K) Box-and-whisker plots showing transcriptional changes (Log_2_ fold change in RNA-seq signal) following BRD2 depletion in A382 cells, with genes stratified by decreased (Down), unchanged (No change), or increased (Up) chromatin accessibility at BRD2-bound promoters (TSS ± 2 kb). *p* values were calculated using the Wilcoxon test with Benjamini-Hochberg correction. (L) Box-and-whisker plots comparing transcriptional changes (Log_2_ fold change in RNA-seq signal) of MES-functional and non-MES genes following BRD2 depletion in A382 cells. The *p* value was determined using the Wilcoxon test. (M) Metaplots (top) and heatmaps (bottom) showing BRD2 and NSD2 chromatin occupancy centered on NSD2 binding peaks (±3 kb), revealing extensive genomic co-occupancy of BRD2 and NSD2. (N) Venn diagram showing the overlap of high-confidence NSD2 and BRD2 peaks identified by CUT&Tag profiling of two independent biological replicates. (O, P) Metaplots (top) and heatmaps (bottom) showing chromatin accessibility at NSD2 and BRD2 shared binding peaks (±3 kb from peak centers) following depletion of BRD2 (sgBRD2; O) and NSD2 (sgNSD2; P) compared with control (sgNeg). (Q) Kaplan-Meier survival curves comparing overall survival among the indicated experimental groups. Survival probability (%) is plotted against time (days).

To investigate the chromatin basis of this transcriptional convergence, we performed CUT&Tag to characterize the genome-wide occupancy of BRD2 in A382 cells (**Fig. S6J**). Approximately 31.45% of BRD2 peaks localized to promoter regions, with the remainder distributed across distal genomic regions. ATAC-seq following BRD2 depletion revealed a preferential reduction in chromatin accessibility at BRD2-bound regions compared with unbound regions, accompanied by reduced expression of associated genes (**Fig. 6H, I, Fig. S6K**). Notably, MES-associated gene loci exhibited a significantly greater reduction in chromatin accessibility than non-MES gene loci (**Fig. 6J**). Although genes associated with BRD2-bound regions displayed heterogeneous transcriptional responses to BRD2 depletion, MES-associated genes were preferentially downregulated (**Fig. 6K, L**). These observations closely mirror the chromatin and transcriptional consequences of NSD2 depletion, suggesting that NSD2 and BRD2 sustain mesenchymal transcription through a shared chromatin regulatory mechanism.

To determine whether this functional convergence reflects their occupancy at common genomic targets, we integrated the genome-wide chromatin occupancy profiles of NSD2 and BRD2. Remarkably, over 93% of NSD2-bound loci were also occupied by BRD2, revealing extensive genomic co-occupancy between these two epigenetic regulators (**Fig. 6M, N**). Depletion of either NSD2 or BRD2 markedly reduced chromatin accessibility at their co-occupied loci (**Fig. 6O, P**), consistent with their highly concordant transcriptional responses (**Fig. 6E**). To establish the biological relevance of this shared regulatory mechanism in vivo, we examined the consequences of NSD2 or BRD2 depletion on GBM tumorigenicity using patient-derived orthotopic xenograft models. Whereas control AkaLuc-expressing GSC23 cells formed robust intracranial tumors in immunodeficient mice, depletion of either NSD2 or BRD2 markedly impaired tumor growth and significantly prolonged the survival of recipient mice (**Fig. 6Q**), underscoring the functional importance of both regulators in sustaining GBM fitness in vivo. Collectively, these findings uncover a shared epigenetic regulatory network in which NSD2 and BRD2 extensively co-occupy genomic regulatory regions and coordinately maintain chromatin accessibility, mesenchymal transcription, and malignant fitness.

### NSD2 physically associates with BRD2 and sustains its protein stability to maintain mesenchymal identity

The extensive genomic co-occupancy and transcriptional cooperation between NSD2 and BRD2 prompted us to investigate the molecular basis of their physical association. Reciprocal co-immunoprecipitation (co-IP) assays confirmed a robust association between NSD2 and BRD2 (**Fig. 7A**). To delineate the molecular determinants underlying this interaction, we generated a series of domain-specific deletion and truncation mutants of NSD2 and BRD2 and systematically assessed their association by co-IP. BRD2 contains two bromodomains (BD1 and BD2) that mediate acetylated chromatin recognition and an extraterminal (ET) domain that facilitates protein-protein interactions. Notably, deletion of the ET domain markedly compromised the association of BRD2 with NSD2, implicating the ET domain as a critical determinant of their interaction (**Fig. 7B, C**). NSD2 possesses a conserved catalytic SET domain, five plant homeodomains (PHD), two proline-tryptophan-tryptophan-proline (PWWP) domains, and one high mobility group box (HMG-box) domain, all of which are involved in nucleosome binding ^27,61,62^. Whereas deletion of individual functional domains within NSD2 did not substantially disrupt its association with BRD2, removal of an extended N-terminal region nearly abolished this interaction (**Fig. 7D-F, Fig. S7A**). These observations suggest that the association of NSD2 with BRD2 depends on an extended interaction interface or the structural integrity of its N-terminal region rather than a single discrete functional domain.

**Fig. 7.**
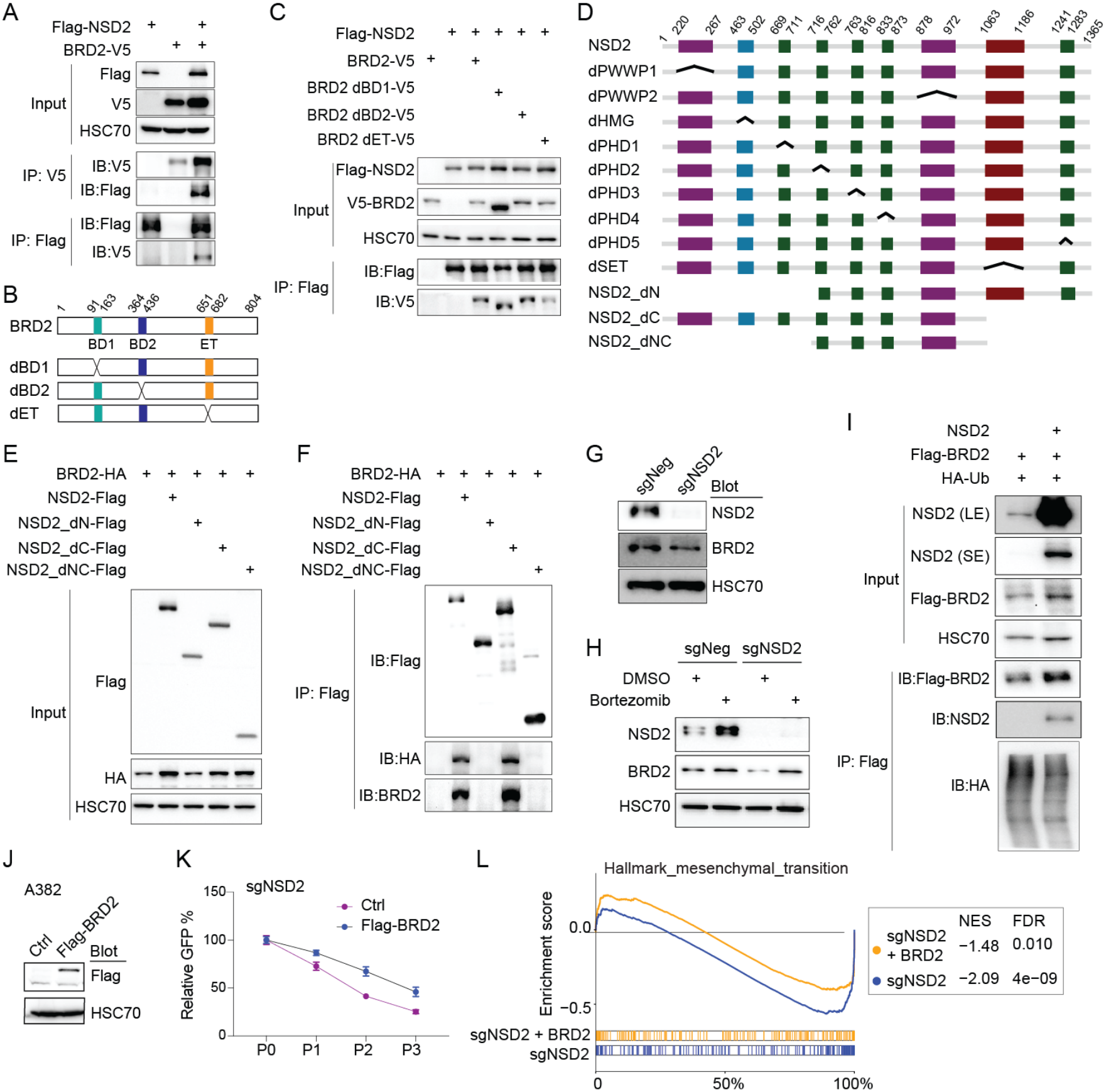
NSD2 sustains the MES state of GBM by maintaining BRD2 protein levels. (A) Reciprocal co-immunoprecipitation (co-IP) and immunoblot (IB) analysis of Flag-tagged NSD2 and V5-tagged BRD2 proteins to assess their physical associations. IP was performed using anti-V5 or anti-Flag antibodies, followed by western blotting with the indicated antibodies. HSC70 served as a loading control for the input samples. (B) Schematic representation of full-length BRD2 (804 amino acids) and its domain deletion mutants lacking the first bromodomain (dBD1), second bromodomain (dBD2), or extraterminal domain (dET). Numbers indicate amino acid positions. (C) Co-IP analysis to map the BRD2 domains required for its association with NSD2. Flag-tagged NSD2 was co-expressed with V5-tagged full-length BRD2 or the indicated domain deletion mutants (dBD1, dBD2, and dET). Flag immunoprecipitates were analyzed by immunoblotting with anti-Flag and anti-V5 antibodies. HSC70 served as a loading control for the input samples. (D) Schematic representation of full-length NSD2 and its deletion mutants lacking individual functional domains, including the PWWP domains (dPWWP1 and dPWWP2), high-mobility group domain (dHMG), plant homeodomain zinc fingers (dPHD1-5), and catalytic SET domain (dSET), as well as mutants lacking the N-terminal (dN), C-terminal (dC), or both terminal regions (dNC). (E, F) Co-IP analysis to map the NSD2 domains required for its association with BRD2. HA-tagged BRD2 was co-expressed with Flag-tagged full-length NSD2 or the indicated domain deletion mutants (NSD2_dN, NSD2_dC, and NSD2_dNC). Flag immunoprecipitates were analyzed by immunoblotting with anti-HA and anti-Flag antibodies. HSC70 served as a loading control for the input samples. (G) Western blots showing expression of NSD2 and BRD2 in control (sgNeg) and NSD2 depleted (sgNSD2) A382 cells. HSC70 serves as a loading control. (H) Western blot analysis of NSD2 and BRD2 protein levels in both control (sgNeg) and NSD2 depleted (sgNSD2) cells treated with the proteasome inhibitor bortezomib or vehicle control (DMSO). HSC70 served as a loading control. (I) Ubiquitination assay to assess the effect of NSD2 on BRD2 ubiquitination. Flag-tagged BRD2 and HA-tagged ubiquitin (HA-Ub) were co-expressed in the presence or absence of NSD2. Flag immunoprecipitates were analyzed by immunoblotting with the indicated antibodies. HSC70 serves as a loading control for the input samples. LE, long exposure; SE, short exposure. (J) Western blots showing over-expression of Flag-tagged BRD2 in A382 cells. HSC70 serves as a loading control. (K) Cellular competition-based GFP dropout assays of sgNSD2_2 in indicated GBM cells expressing empty vector control (Ctrl) or Flag-tagged BRD2 cDNA (Flag-BRD2). Plotted is the mean ± S.D. (normalized to P0, n=3 biologically independent samples). (L) GSEA plot of the Hallmark mesenchymal transition gene set following NSD2 depletion (sgNSD2, blue) with or without BRD2 overexpression (orange), showing that BRD2 overexpression partially restores the mesenchymal transcriptional program suppressed by NSD2 depletion.

Intriguingly, NSD2 depletion markedly reduced BRD2 protein abundance without significantly altering its mRNA levels, suggesting that NSD2 regulates BRD2 at the post-transcriptional level (**Fig. 7G, Fig. S7B, C**). Consistent with this possibility, proteasomal inhibition restored BRD2 protein abundance in NSD2-deficient A382 cells, implicating the ubiquitin-proteasome pathway in NSD2-mediated regulation of BRD2 stability (**Fig. 7H**). To further investigate this mechanism, we examined BRD2 ubiquitination in the presence or absence of ectopically expressed NSD2. Notably, NSD2 overexpression attenuated the ubiquitination signal associated with BRD2 despite increasing its protein abundance (**Fig. 7I**), suggesting that NSD2 maintains BRD2 protein stability by limiting its ubiquitin-mediated proteasomal degradation. These findings raised the possibility that BRD2 destabilization contributes to the proliferative and transcriptional defects induced by NSD2 depletion. To test this hypothesis, we ectopically expressed BRD2 in NSD2-deficient GBM cells and assessed cellular fitness using GFP-based competitive proliferation assays (**Fig. 7J, K**). Restoration of BRD2 expression significantly rescued the proliferative defects induced by NSD2 depletion, indicating that BRD2 functions, at least in part, as a downstream effector of NSD2-mediated GBM fitness. Importantly, ectopic expression of BRD2 also significantly restored MES-associated transcriptional programs compromised by NSD2 depletion (**Fig. 7L, Fig. S7D**), further functionally linking NSD2-mediated BRD2 stabilization to the maintenance of mesenchymal transcriptional identity.

Collectively, these findings identify the N-terminal region of NSD2 and the ET domain of BRD2 as critical molecular determinants of their physical association and uncover a previously unrecognized role for NSD2 in maintaining BRD2 protein homeostasis. Beyond their extensive genomic co-occupancy and coordinated regulation of chromatin accessibility, NSD2 supports BRD2 protein stability by limiting its ubiquitin-mediated proteasomal degradation. These findings establish a mechanistic hierarchy within the NSD2-BRD2 regulatory axis, whereby NSD2 sustains mesenchymal transcriptional identity and malignant fitness, at least in part, through the stabilization of BRD2.

### An NPC/MES-like phenotype is associated with elevated *NSD2* and *BRD2* expression and poor survival in GBM

Next, we sought to determine the clinical relevance of this epigenetic axis and its association with the NPC/MES hybrid phenotype across independent GBM patient cohorts. To extend our single-nucleus findings to bulk tumor transcriptomes, we applied StateScope ^63^ to TCGA-GBM RNA-seq data using the million-nucleus GBM-Space atlas as a reference (**Fig. 8A**). Reference-guided deconvolution and expression refinement enabled the reconstruction of malignant-cell expression profiles, from which nine latent transcriptional programs were identified (**Fig. 8B**). Among these, Malignant_2 exhibited the strongest positive correlation with the continuous NPC/MES signature score, linking this program to the hybrid malignant state identified at single-nucleus resolution.

**Fig. 8.**
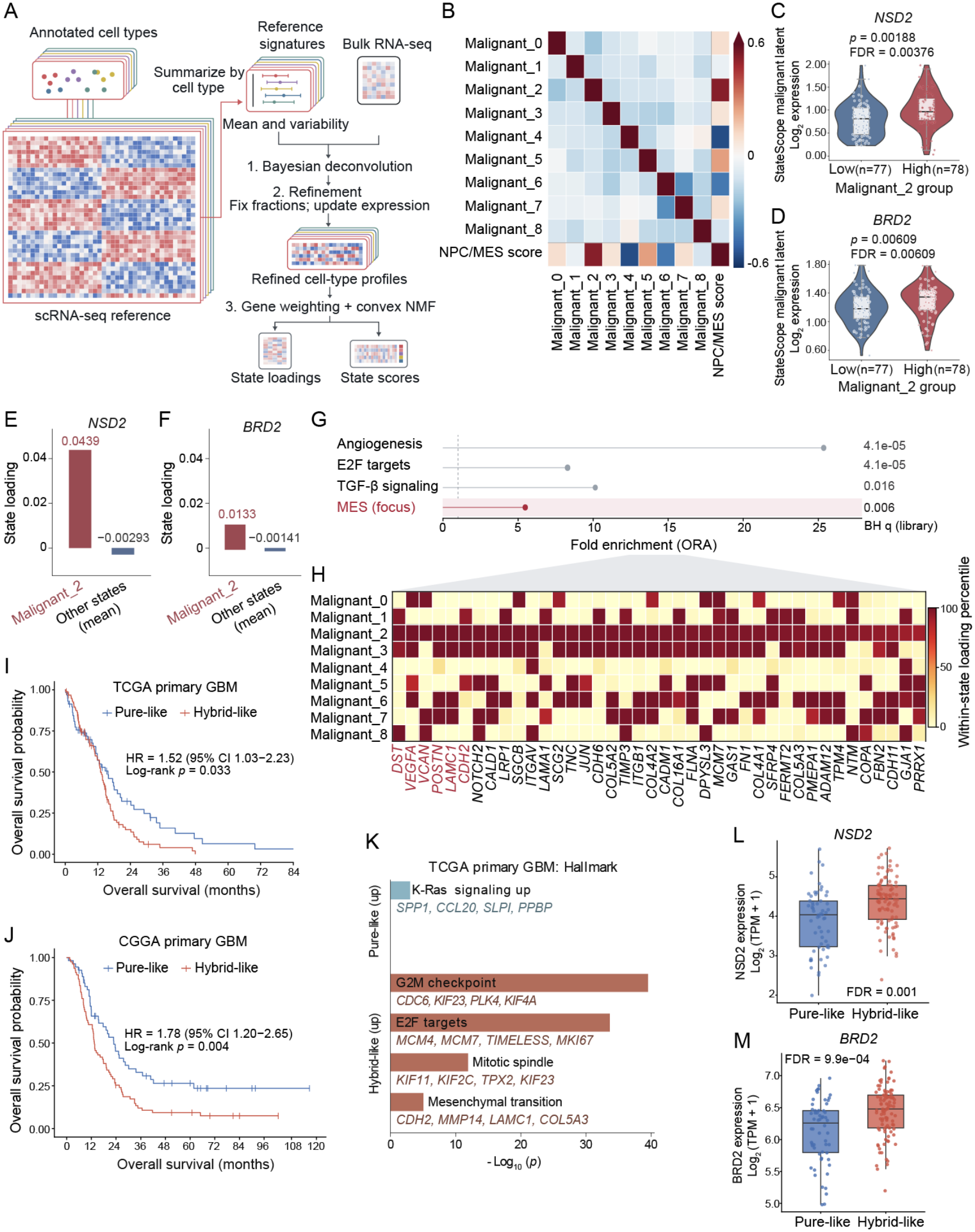
Clinical relevance of the *NSD2* and *BRD2* expression associated with NPC/MES hybrid program in GBM. (A) Overview of the StateScope workflow integrating a snRNA reference with TCGA-GBM data. Cell-type reference signatures guide Bayesian deconvolution and expression refinement, followed by gene weighting and convex non-negative matrix factorization to identify malignant transcriptional states and their gene loadings and sample-level scores. (B) Pairwise Spearman correlations among nine StateScope malignant-state scores and the NPC/MES marker score across TCGA-GBM samples. Colors indicate correlation coefficients, with red and blue representing positive and negative correlations, respectively. (C, D) StateScope-inferred malignant-cell expression of *NSD2* and *BRD2* in TCGA-GBM tumors with low or high Malignant_2 scores. Violin plots show expression distributions, with individual samples and inset boxplots. Statistical comparisons used two-sided Mann-Whitney U tests. (E, F) *NSD2* and *BRD2* gene loadings in Malignant_2 compared with their mean loadings across the other eight malignant states. (G) Overrepresentation analysis of genes with high positive loadings in Malignant_2, showing selected Hallmark programs. Point positions indicate fold enrichment, and point size increases with the number of overlapping genes. The dashed line marks a fold enrichment of 1. (H) Heatmap of the Hallmark mesenchymal-associated genes with the highest Malignant_2 loadings across nine malignant states. Colors indicate gene-loading percentiles within each state. (I, J) Kaplan-Meier overall survival curves for Pure-like and Hybrid-like tumors in the TCGA and CGGA GBM cohorts. (K) Selected GO Hallmark pathways enriched among genes upregulated in Pure-like or Hybrid-like tumors in the TCGA-GBM cohorts. (L, M) *NSD2* and *BRD2* expression in Pure-like and Hybrid-like tumors from the TCGA GBM cohorts.

Notably, higher Malignant_2 scores were associated with elevated inferred malignant-cell expression of both *NSD2* and *BRD2*, which also exhibited higher gene loadings in Malignant_2 relative to their average loadings across the remaining programs (**Fig. 8C-F**). Functional enrichment analysis of Malignant_2-associated genes revealed prominent angiogenesis, E2F target, TGF-β signaling, and mesenchymal transition signatures, with significant enrichment of the Hallmark mesenchymal gene set (FDR = 0.006) (**Fig. 8G, Fig. S8A, B**). Several mesenchymal-associated genes, including *VCAN*, *POSTN*, and *VEGFA*, ranked highly within this program (**Fig. 8H**). These findings recapitulate the combined proliferative and mesenchymal features of the NPC/MES population identified at single-nucleus resolution and further associate this phenotype with elevated *NSD2* and *BRD2* expression.

To investigate whether the NPC/MES-like phenotype is associated with clinical outcomes, we stratified primary GBM tumors into hybrid-like and pure-like groups based on cell-state signature scores. Using a survival-optimized cutoff established in TCGA, we found that patients with hybrid-like tumors exhibited significantly shorter overall survival than those with pure-like tumors (HR = 1.52, 95% CI = 1.03-2.23; Log-rank *p* = 0.033) (**Fig. 8I**). Importantly, application of the same cutoff to the independent CGGA cohort ^64^ reproduced this association (HR = 1.78, 95% CI = 1.20-2.65; Log-rank *p* = 0.004), supporting the clinical relevance of the NPC/MES-like phenotype across independent patient populations (**Fig. 8J**).

Comparative transcriptomic analyses revealed consistent enrichment of proliferation-associated programs in hybrid-like tumors across both cohorts, including E2F targets, G2/M checkpoint, and mitotic spindle signatures. Gene Ontology analysis further highlighted chromosome segregation and mitotic processes, whereas pure-like tumors preferentially exhibited immune-related programs. Mesenchymal-associated transcriptional activity was additionally enriched in hybrid-like tumors in TCGA (**Fig. 8K, Fig. S8C-E**). Strikingly, both *NSD2* and *BRD2* were significantly upregulated in hybrid-like tumors in TCGA (FDR = 0.001 and 9.9 × 10⁻⁴, respectively) and CGGA (FDR = 0.004 and 0.026, respectively), extending their association with the NPC/MES-like phenotype across independent clinical cohorts (**Fig. 8L, M, Fig. S8F, G**).

Together, these findings identify a clinically relevant NPC/MES-like phenotype characterized by elevated *NSD2* and *BRD2* expression, enhanced proliferative transcriptional activity, and unfavorable patient outcomes. Integrating these clinical observations with our functional and mechanistic studies establishes a link between NSD2-BRD2-mediated epigenetic regulation, aggressive malignant cellular identity, and GBM fitness, nominating this regulatory axis as a potential therapeutic vulnerability.

## Discussion

Intratumoral heterogeneity and cellular plasticity are fundamental barriers to effective GBM treatment. Although single-cell transcriptomic studies have extensively characterized the diversity and dynamic organization of malignant cellular states, the epigenetic mechanisms that sustain these states remain incompletely understood. Here, through the integration of single-nucleus transcriptomics, unbiased functional genetic screening, proximity proteomics, and genome-wide chromatin profiling, we identify a previously unrecognized functional partnership between NSD2 and BRD2. Our findings reveal a cooperative epigenetic mechanism that sustains mesenchymal transcriptional identity and malignant fitness, linking molecular chromatin regulation to clinically relevant cellular heterogeneity in GBM.

A notable finding of this study is the identification of a proliferative NPC/MES hybrid state that combines neural progenitor-associated and mesenchymal transcriptional features. Whereas conventional mesenchymal states are prominently associated with hypoxia, inflammatory signaling, and therapeutic resistance, the NPC/MES population additionally exhibits robust proliferative activity. This coexistence of developmental, proliferative, and mesenchymal features highlights the complexity of malignant cellular identity beyond conventional transcriptional classifications. The coexistence of distinct cellular states within shared CNV-defined clonal backgrounds further supports a contribution of non-genetic mechanisms to GBM heterogeneity. Importantly, analyses of independent patient cohorts associate the NPC/MES-like phenotype with elevated *NSD2* and *BRD2* expression and unfavorable clinical outcomes, underscoring the clinical relevance of hybrid malignant states that integrate proliferative and mesenchymal properties.

The convergence of single-nucleus transcriptomic profiling and unbiased functional genetic screening identifies NSD2 not merely as a marker of aggressive malignant cellular identity but as a preferential epigenetic dependency in GBM. Genetic disruption of NSD2 suppresses GBM proliferation and tumor growth while compromising mesenchymal transcriptional programs. Mechanistically, NSD2 preferentially maintains chromatin accessibility at its occupied loci, with particularly pronounced effects on mesenchymal-associated genes. These findings extend the established oncogenic functions of NSD2 and suggest that its contribution to malignant fitness is intimately linked to the maintenance of transcriptional programs underlying aggressive cellular identity.

A central conceptual advance of this study is the discovery that NSD2 cooperates with BRD2 to sustain the mesenchymal chromatin landscape. Although histone methyltransferases and bromodomain-containing proteins have individually been implicated in oncogenic transcription, how these distinct classes of epigenetic regulators functionally cooperate to maintain malignant cellular identity remains poorly understood. The extensive genomic co-occupancy of NSD2 and BRD2, together with their highly concordant effects on chromatin accessibility and transcription, reveals a shared regulatory network that sustains mesenchymal identity. Moreover, the involvement of the NSD2 N-terminal region and the BRD2 ET domain in their physical association suggests that cooperation between epigenetic writers and readers may extend beyond the canonical deposition and recognition of histone modifications. Unexpectedly, we uncover an additional regulatory mechanism whereby NSD2 sustains BRD2 protein stability by limiting its ubiquitin-mediated proteasomal degradation. Restoration of BRD2 expression in NSD2-deficient GBM cells significantly rescues both proliferative defects and mesenchymal gene expression, establishing a functional hierarchy within the NSD2-BRD2 axis. These findings reveal a previously unrecognized mode of epigenetic cooperation in which one chromatin regulator maintains the protein homeostasis of another, thereby reinforcing a shared transcriptional network. Such regulatory coupling may represent a broader mechanism through which distinct classes of epigenetic regulators coordinate chromatin organization and stabilize cellular identity.

The therapeutic implications of these findings are particularly relevant to GBM, where cellular plasticity enables malignant cells to adapt to therapeutic pressure and evade treatment. Rather than targeting individual malignant populations defined by transient transcriptional identities, disrupting the epigenetic machinery that sustains aggressive cellular states may offer a strategy to constrain tumor adaptability. The preferential dependency of GBM on NSD2 and BRD2, together with their cooperative regulation of mesenchymal transcription, provides a rationale for therapeutically targeting this regulatory axis. Defining the structural basis of their association may further reveal opportunities to selectively disrupt this oncogenic partnership.

Several important questions remain. Although trajectory inference and clonal analyses support the existence of transcriptional plasticity, longitudinal lineage-tracing studies will be necessary to determine whether NSD2-BRD2 cooperation actively drives the acquisition of the NPC/MES state or primarily sustains its identity. The relative contributions of NSD2 catalytic activity, BRD2 chromatin recognition, and their physical association to mesenchymal transcription also warrant further investigation. Moreover, whether disrupting this regulatory axis constrains therapy-induced mesenchymal transitions, enhances treatment sensitivity, and limits tumor recurrence remains to be established.

In conclusion, our study uncovers a cooperative epigenetic mechanism through which NSD2 and BRD2 sustain mesenchymal transcriptional identity and malignant fitness in GBM. By linking the molecular cooperation of epigenetic regulators to clinically relevant malignant cellular states, these findings provide a framework for understanding how aggressive cellular identities are sustained in GBM and highlight the potential of targeting the epigenetic machinery underlying tumor plasticity rather than individual malignant cellular states to overcome therapeutic resistance.

## Methods

### Cell culture

A382, A172, U87, U343, LN464, U118, U251, U373, and HEK293T cells were maintained in DMEM supplemented with 10% fetal bovine serum (FBS) and penicillin/streptomycin. GBM stem cell lines GSC23 and GSC1517 was cultured in DMEM/F-12 medium supplemented with epidermal growth factor (EGF, 20 ng/ml), fibroblast growth factor 2 (FGF2, 20 ng/ml), N-2 supplement, and B27 supplement. All cultures were incubated at 37 °C in a humidified atmosphere containing 5% CO₂. Cells were routinely tested and confirmed to be mycoplasma-free. Neurosphere diameters were quantified using ImageJ software. All cell lines underwent short tandem repeat (STR) profiling to confirm their identity.

### Plasmid construction

Individual sgRNAs were cloned into lentiviral expression vectors containing an optimized sgRNA scaffold backbone Lenti sgRNA GFP or Neomycin for targeting human genes ^50^. For each sgRNA construct, two reverse complimentary oligonucleotides containing the sgRNA sequence and compatible backbone overhangs were annealed and phosphorylated with T4 polynucleotide kinase, then ligated into BsmB1-digested sgRNA expression backbones using T4 DNA ligase. To improve transcriptional efficiency driven by the U6 promoter, an additional 5’ G nucleotide was added to all sgRNAs lacking a 5’ G base. Sequences of all sgRNAs and shRNAs used in this study are provided in Supplementary Table 1. Wildtype NSD2 cDNA was amplified using Phusion Flash High-Fidelity PCR Master Mix and cloned into the pHAGE-Puro or pHAGE-GFP vectors using the In-Fusion cloning system ^65^. A 3X-Flag tag was added to the C-terminus of NSD2 cDNA. For inducible expression, NSD2 and BioID2 fusion cDNAs were inserted into the pCW-Cas9 vector (Addgene #50661) by replacing the original Cas9 coding sequence, generating pCW-BioID2-NSD2 and pCW-NSD2-BioID2 constructs. For in vivo imaging, the LV_AkaLuc vector used in orthotopic brain transplantation experiments was generated using the synthetic firefly luciferase mutant *AkaLuc* (GenBank: LC320664.1; Genscript) ^50^. The *E. coli* Stbl3 strain was used for transformation and propagation of all plasmid constructs.

### Virus transduction

Lentivirus was produced in HEK293T cells by co-transfecting lentiviral expression plasmids with the helper packaging plasmids pVSVg and psPAX2 (Addgene #12260) using the polyethylenimine (PEI 25,000) transfection reagent. HEK293T cells were seeded one day prior to transfection at approximately 80% confluency. For each 10-cm dish, 10 µg of lentiviral expression plasmid, 5 µg of pVSVg, 7.5 µg of psPAX2, and 30 µl of 1 mg/ml PEI were combined, incubated briefly, and added to the cells. Six to eight hours post-transfection, the media was replaced with fresh DMEM containing 10% FBS. Virus-containing supernatants were collected and pooled at 24-, 48-, 72-, and 96-hours post-transfection, followed by filtration through a 0.45 µm PVDF filter. For infection, target cells were incubated with viral supernatant supplemented and centrifuged at 1,500 rpm for 30 minutes at room temperature (“spinfection”). Media was replaced 24 hours post-infection. GFP expression was assessed 48 hours post-infection using a Novocyte flow cytometer (BD Bioscience). When applicable, antibiotic selection was initiated 48 hours post-infection using 1 µg/ml puromycin, 1 mg/ml blasticidin, and/or 1 mg/ml G418.

### Competition-based cell proliferation assay

Parental or Cas9-expressing human cancer cell lines were infected with sgRNA or cDNA constructs linked to a GFP reporter, respectively. The percentage of GFP-positive cells was measured every 3-4 days starting from day 3 post-infection (defined as the initial time point) using a Novocyte flow cytometer (BD Bioscience). GFP percentages over the time course were normalized to the initial GFP% (typically 30-70%). For each target, the average GFP% from two to three independent sgRNAs was used to determine the relative abundance of sgRNA- or cDNA-positive cell populations.

### Western blot

Cells were lysed in RIPA buffer supplemented with a protease inhibitor cocktail (Sigma-Aldrich) and incubated on ice for 30 min. Lysates were centrifuged at 13,000 × g for 15 min, and supernatants were collected and quantified using the BCA Protein Assay Kit (Thermo Fisher Scientific). Samples were mixed with 2× Laemmli sample buffer (Bio-Rad) containing 5% β-mercaptoethanol and boiled at 95°C for 5 min. Whole-cell extracts were resolved by SDS-PAGE and transferred to nitrocellulose membranes. Membranes were blocked with 5% nonfat milk in TBST, incubated overnight at 4°C with primary antibodies diluted in 5% nonfat milk, washed three times with TBST, and then incubated with HRP-conjugated secondary antibodies for 1 h at room temperature. Protein signals were detected using SuperSignal West Dura Extended Duration Substrate (Thermo Fisher Scientific).

### Acquisition of Human GBM Transcriptomic Datasets

Single-nucleus RNA sequencing (snRNA-seq) count matrices and associated metadata were obtained from GBM-Space (https://www.gbmspace.org/) ^46^, which profiled multiple spatially distinct regions of 12 primary IDH-wild-type GBM. The atlas comprised 36,601 gene features and 1,025,329 nuclei, including 657,275 malignant nuclei and 368,054 nuclei from the tumor microenvironment. Original annotations for donor identity, sampling site, malignancy status, and cellular state were retained. For cell-state-specific analyses, we included 631,025 malignant nuclei classified into nine Neftel-like transcriptional states: AC, AC/MES, MES, NPC1, NPC2, NPC1/OPC, NPC/MES, OPC, and OPC/NPC2 ^6^. Nuclei passing quality control were subjected to normalization and log transformation for downstream analyses. State-specific marker genes were identified using the Wilcoxon rank-sum test implemented in Scanpy ^66^, comparing each state against all other malignant states. For spatial transcriptomic analyses, 10x Genomics Visium gene transcript counts, spot coordinates, and corresponding tissue images for section GSM7596587 were obtained from the Gene Expression Omnibus (GEO; accession GSE237183) ^67^. For bulk transcriptomic and clinical analyses, RNA-seq expression profiles and corresponding clinical records were matched by patient identifiers for The Cancer Genome Atlas glioblastoma cohort (TCGA-GBM) ^53^ and the Chinese Glioma Genome Atlas cohort (CGGA mRNAseq_693) ^64^.

### Pathway enrichment analysis and Candidate Prioritization

We performed preranked gene set enrichment analysis (GSEA) ^68^ in GSEApy ^69^. We tested Gene Ontology (GO) ^70^ and MSigDB Hallmark ^71^ gene sets together. We estimated the false discovery rate (FDR) across the combined collection. Moreover, we also curated a set of 182 genes associated with epigenetic regulation. We assessed enrichment of this gene set across the nine states using pre-ranked GSEA and Benjamini-Hochberg correction ^72^.

### Spatial Mapping of Malignant Cell States

Following quality control, spatial gene expression data were normalized and log-transformed. Up to 2,000 nuclei were randomly sampled from each malignant state and other atlas-defined cell classes. Spatial mapping was performed using Tangram ^73^ in cluster mode for 1,000 epochs. Projected scores were normalized within each spot and visualized alongside measured NSD2 expression.

### Trajectory and Pseudotime Analysis

Trajectories were inferred using Slingshot ^74^ on the first 30 Harmony-corrected principal components, initially without a specified root and subsequently with OPC as the root. For the OPC → NPC1/OPC → NPC1 → NPC/MES lineage, pseudotime was rescaled from 0 to 1 using the weighted medians of OPC and NPC/MES, respectively. Gene set scores were calculated by averaging standardized gene expression values for each nucleus, including those of the Verhaak mesenchymal signature ^4^. Pseudotime was divided into 20 equal intervals. Within each interval, we calculated lineage-weighted averages of gene set scores, NSD2 expression and detection rates. The resulting curves were smoothed using Gaussian kernel regression.

### CNV-Based Clonal Analysis

To infer autosomal CNVs from expression data, we used infercnvpy, with 5,000 randomly selected nonmalignant nuclei from AT15 as the reference. CNV profiles were calculated using 100-gene windows with a step size of 10 and a dynamic threshold of 1.5. Putative tumor clones were identified by PCA and Leiden clustering ^75^ of CNV profiles across all malignant nuclei from AT15. We then examined the distribution of OPC, NPC1/OPC, NPC1 and NPC/MES states within each inferred clone.

### Virtual Perturbation of NSD2

We used GenKI ^59^ to simulate NSD2 depletion in NPC/MES nuclei by removing its connections in the gene regulatory network. Genes were ranked by the Kullback-Leibler divergence between their latent distributions before and after perturbation. The resulting rankings were used for gene set enrichment analysis after excluding NSD2.

### Malignant Cell State Deconvolution Using Statescope

We used Statescope ^63^ to deconvolve bulk RNA-seq profiles from TCGA-GBM tumors using GBM-Space snRNA-seq data as the reference. Malignant nuclei were grouped into a single reference population, alongside nine tumor microenvironment cell classes. Malignant transcriptional programs were identified by applying convex non-negative matrix factorization to the weighted, deconvolved malignant-cell expression profiles. The nine-component solution was used for downstream analyses. NPC/MES activity was calculated by averaging the standardized expression of NPC/MES marker genes in each tumor. Spearman correlation analysis was used to identify the component most strongly associated with NPC/MES activity. We compared NSD2 and BRD2 gene loadings across the nine components. Their inferred malignant-cell expression was further compared between tumors with high and low component scores using two-sided Mann-Whitney U tests.

### Bulk Tumor Classification and Survival Analysis

We used GSVA ^76^ to quantify NPC/MES, NPC2 and MES transcriptional programs in TCGA and CGGA tumors. Signature scores were standardized within each cohort. A relative hybrid score was calculated by subtracting the higher of the NPC2 and MES scores from the NPC/MES score. To classify tumors according to their relative hybrid scores, we identified the cutoff that maximized the difference in overall survival between groups in TCGA using maximally selected log-rank statistics ^77^. Conditional Monte Carlo simulations were used to adjust for cutoff selection. Tumors with scores above the cutoff were designated hybrid-like and those with lower or equal scores pure-like. This classification was subsequently validated in the independent CGGA cohort using the same cutoff. Overall survival was assessed using Kaplan-Meier analysis and log-rank tests. Genes upregulated in hybrid-like tumors were analyzed for enrichment of Hallmark and GO Biological Process gene sets using clusterProfiler ^78^.

### RNA-Seq library preparation

RNA was extracted by using TRIzol reagent according to standard protocol (Thermo Fisher Scientific). Briefly, 1×10^6^ cells were lysed in 1 mL TRIzol and 500 µL chloroform was added and incubated at room temperature for 5 minutes and centrifuged for 15 minutes at 4 °C. Aqueous phases were collected and mixed with equal volume of isopropanol and incubated for 10 minutes. RNA was pelleted by centrifugation at 4 °C for 15 minutes at 13,000xg, followed by wash with 75% ethanol and dissolved in RNase-free water. For RNA-seq library preparation, 50∼100 ng DNase I treated total RNA were mixed with RNase inhibitor, Oligo dT and dNTP and incubated at 72 °C for 5 minutes then cool it on ice. cDNA synthesis mixture containing SuperScript II, RNase Inhibitor, SuperScript II first strand buffer, DTT, Betaine and MgCl2 were added to the annealed RNA mixture. cDNA synthesis mixture was placed on Thermocycler for 90 minutes at 42 °C and 70 °C for 15 minutes. To fragmentize DNA-RNA hybrid, home-made Tn5, tagmentation buffer, RNase inhibitor, 40% PEG8000 and ATP were added to the DNA-RNA hybrid mixture for 30 minutes at 55 °C. To fill-in the gap left by Tn5, Bst 2.0 WarmStart DNA polymerase and Q5 High-Fidelity 2x Master mixture was added to the tagmentation products for 15 minutes at 65 °C and 80 °C for 20 minutes. To amplify the tagmentation production, uniquely indexed i5 and i7 primers and Q5 High-Fidelity 2x Master mixture was added to the reaction. PCR conditions used to amplify tagmentanted product is: 98 °C for 30 seconds, 15 cycles of 98 °C 20 seconds, 60 °C for 20 seconds and 72 °C for 2 minutes and followed by final extension of 72 °C for 5 minutes. For PCR product clean-up, 0.8x Ampure XP beads were used according to the standard protocol.

### RNA-seq data analysis

Raw sequencing reads were aligned to the human reference genome (hg38) using RSEM ^79^. Differentially expressed genes were identified with DESeq2 ^80^. Genes with FPKM (Fragments per kilobase per million) > 0.5 in control samples were considered expressed and included in downstream analyses. Fold-changes in FPKM were calculated using biological replicates of control (empty vector or sgNeg) and experimental samples (cDNA overexpression vector sgRNAs targeting the indicated genes). Gene Set Enrichment Analysis (GSEA) was performed according to standard protocols using all available signatures from the Molecular Signatures Database v6.2 (MSigDB) ^68^, as well as custom signatures generated in this study.

### RT-qPCR

Total RNA was extracted from each sample using TRIzol (Thermo Fisher Scientific). Briefly, 1-5 × 10^6^ cells were lysed in 1 ml TRIzol for 5 min at room temperature, followed by a 5 min incubation with chloroform. The aqueous phase was collected after centrifugation at 13,000 rpm for 15 min at 4°C. RNA was precipitated with 500 µl isopropanol, washed with 75% ethanol, and dissolved in RNase-free water. One to five micrograms of RNA per sample were treated with DNase I and reverse-transcribed into cDNA using SuperScript III (Thermo Fisher Scientific) according to the manufacturer’s protocol. RT-PCR was performed using Applied Biosystems Power SYBR Green Master Mix on an ABI 7900HT Fast Real-Time PCR system. All gene expression data were normalized to *GAPDH*.

### CUT&Tag experiment and data analysis

Briefly, 500,000 cells were harvested and washed twice with PBS. 10 µL activated concanavalin A coated magnetic beads (Bangs Laboratories) were added to sample and incubate for 10 minutes. The cells attached to beads were resuspended to 50 µL Dig-wash Buffer (20 mM HEPES pH7.5; 150 mM NaCl; 0.5 mM Spermidine; 1x Protease inhibitor cocktail; 0.1% Digitonin; 2 mM EDTA) containing anti-Flag antibody at 4 degree overnight. The next day, secondary antibody against mouse was added to the cell-beads mixture for 30 minutes. Cells were washed twice using Dig-Wash buffer to remove unbound antibodies. A final concentration of about 0.04 µM home-made pA-Tn5 adapter complex made in Dig-300 buffer (0.1% Digitonin, 20 mM HEPES, pH 7.5, 300 mM NaCl, 0.5 mM Spermidine, 1x Protease inhibitor cocktail) were used to resuspend cell-beads mixture for 1 hour. Cells were washed twice with Dig-300 buffer. Next, 20 µL Tagmentation buffer (10mM MgCl2 in Dig-300 buffer) was used to resuspend cells and incubate at 37 °C for 1h. To stop tagmentation, 2 volumes of 8 M Guadinine-HCl was added to the cell mixture. To extract DNA, 1.8 x Ampure XP beads were added to cells, and DNA was recovered according to the protocol. To amplify library, 20 µL DNA was mixed with 2 µL of uniquely barcoded i5 and i7 primers and 16 µL NEBNext HiFi 2xPCR Master mix. The PCR mixture was placed in Thermocycler with the following conditions: 72 ° for 5 minutes; 98 °C for 30 seconds; 15 cycles 98 °C for 10 seconds and 63 °C for 30 seconds; final extension at 72 °C for 5 minutes. For post-PCR clean-up, 1.8x Ampure XP beads were added to the PCR product and PCR product were purified based on manufactory protocol. To analyze CUT&Tag data, raw FASTQ files were first trimmed using Trim_galore and then mapped by Bowtie2 ^81^ with the “very-sensitive-local” setting. PCR duplicates were removed using Samtools. To visualize the binding site of each target, bigwig files were generated with BamCoverage with the CPM normalization method. To call peaks, MACS2 call peak was used with q value of 1e-4.

### ATAC-seq library construction and data analysis

A total of 5 × 10⁵ cells were harvested, washed with ice-cold PBS, and resuspended in 500 µl cold lysis buffer (10 mM Tris-HCl, pH 7.4; 10 mM NaCl; 3 mM MgCl₂; 0.1% NP40 or IGEPAL CA-630; 0.1% Tween-20). Fifty microliters of lysate were transferred to a PCR tube and subjected to tagmentation with 25 µl TD buffer, 22.5 µl H₂O, and 2.5 µl transposase at 37°C for 30 min. Tagmented chromatin was purified using MinElute kits and eluted in 20 µl H₂O, followed by library amplification with 2× KAPA HiFi HotStart Readymix (72°C 5 min; 98°C 3 min; 12 cycles of 98°C 20 s, 65°C 15 s, 72°C 60 s; hold at 4°C). Amplified libraries were purified with MinElute columns and quantified on a Bioanalyzer using High Sensitivity DNA Chips (Agilent). Libraries were pooled and sequenced on the Illumina NextSeq platform with paired-end 50 bp reads. Raw reads were evaluated in FASTQ format and mapped to the human genome (hg38) using Bowtie2 ^81^. Peaks were called using MACS2 with a 5% FDR cutoff for narrow or broad peaks ^82^. ATAC-seq tracks were visualized in the UCSC Genome Browser ^83^, and metagene plots were generated ±5 kb around peak centers.

### Microscopy and imaging

Cells were cultured on Nunc Lab-Tek Chamber Slides (Thermo Fisher Scientific, 177402) to ∼80% confluency, washed with PBS, and fixed with 4% PFA in PBS for 20 min at room temperature. After three PBS washes, cells were permeabilized with ice-cold 0.5% Triton X-100 for 5 min, then blocked in 1% BSA with 3% goat serum for 1 hr at room temperature. Primary antibodies including Flag (Sigma, 1:200) were applied overnight at 4°C. After three PBS washes, cells were incubated with secondary antibodies Alexa Fluor 633 goat anti-rabbit IgG (H+L), or Alexa Fluor 488 goat anti-mouse IgG (H+L) (1:1000), or Alexa Fluor 488 conjugated Streptavidin (Thermo Fisher Scientific, 1:200) for 1 hr at room temperature. Nuclei were counterstained with DAPI (10 mg/ml stock, 1:10,000) for 15 min, washed once with PBS, and mounted with EverBrite™ Mounting Medium (Biotium). Slides were stored at 4°C in the dark. Fluorescence was imaged on a Zeiss confocal microscope with a 20× objective and analyzed using Volocity software.

### Orthotopic brain transplantation

GBM cells were transduced with an Aka luciferase-expressing lentiviral plasmid (PGK-Aka-Strawberry-Cre) ^50^. After selection for mStrawberry-positive cells through flow cytometry, cells were transplanted into the brains of NOD.Cg-Prkdc <scid> Il2rg<tm1Wjl>/SzJ. (NSG, Sanford Burnham Prebys Medical Discovery institute) mice. NSG mice were ordered at 7 weeks of age, and injected when the animals were 8 weeks old. For NSD2 or BRD2 depletion in vivo, U87 or GSC23 cells were infected with lentiviral control and NSD2/BRD2 targeting sgRNAs. The brain coordinates used in this study was AP: 0.5 mm, ML: 2.5 MM, and DV: 3 mm. Cells (1×10^4^ of U87 or 1×10^5^ of GSC23 cells) suspended in 4 µl PBS were used for each orthotopic injection. For detection of tumor progression, 100 µl of 30 mM substrate AkaLumine-HCl (AOBIOUS, AOB9983) was injected per mouse intraperitoneally for imaging using the IVIS Spectrum system (Caliper Life Sciences). The 30 mM AkaLumine-HCl stock was prepared by dissolving 50 mg AkaLumine-HCl in 4.9 ml saline and storing aliquots at −80 °C. Images were analyzed using the IVIS Living Image software. All mice were maintained under specific pathogen-free conditions at Sanford Burnham Prebys Medical Discovery Institute (CA, USA). All animal experiments were conducted in accordance with AAALAC standards and institutional IACUC-approved protocols (Protocol No. 24-019). Mice were confirmed healthy before experimentation and regularly monitored throughout the study. Humane endpoints included >15% body weight loss, external tumors exceeding 2 cm, severely impaired mobility or access to food and water, severe respiratory distress, or abdominal pain. At humane endpoints, mice were euthanized by transcardial perfusion with 4% paraformaldehyde under anesthesia, and brains were subsequently fixed in 10% formalin.

### Statistics and reproducibility

Statistical significance was assessed using an unpaired two-tailed Student’s t-test. Data are presented as mean ± S.D., with p < 0.05 considered significant. Overall survival was analyzed using the Kaplan-Meier method, and differences were evaluated with a log-rank test. All micrographs are representative of at least three independent experiments yielding similar results.

## Data availability statement

Next generation profiling datasets generated in this study is available in the Gene Expression Omnibus (GEO) database, https://www.ncbi.nlm.nih.gov/geo/ with accession number GSExxx.

## Acknowledgements

Thanks to members of the Sun laboratory for helpful discussions and suggestions over the course of this study. X.S. is supported by the Sanford Burnham Prebys Medical Discovery Institute start-up funds, the V Foundation for Cancer Research (V2025-028), Curebound (Curebound_25DG10), the American Brain Tumor Association (DG2500078), and the Brain Research Foundation (BRFSG-2026-15). B.L. and S.Z. are supported by the Rare Cancers Research Program Concept Award from the Department of Defense (RA240442 and RA250846). This work is also supported by the National Cancer Institute of the National Institutes of Health under Award Number P30 CA030199 (to the NCI-designated Cancer Center at Sanford Burnham Prebys Medical Discovery Institute). The content is solely the responsibility of the authors and does not necessarily represent the official views of the National Institutes of Health.

## Author contributions

B.L., Q.Y., and X.S. conceived the project. B.L. performed most of the experiments, including cellular assays, RNA profiling, CUT&Tag, and ATAC-seq. Q.Y. and B.L. analyzed GBM patient datasets and multi-omics profiling data. X.S., M.S., and S.L.S. performed orthotopic mouse brain transplantations. M.S. conducted BioID2 assays, immunoprecipitation followed by western blotting, and reagent preparations. L.H. performed microscopy analysis. S.Z. and A.W. performed most of the immunoprecipitation and western blotting analysis. F.F. provided patient-derived GBM stem cell culture lines and constructive discussion. A.V. provided helpful discussion in computational analysis. B.L., Q.Y., and X.S. prepared figures and wrote the manuscript with input from all authors. B.L., Q.Y., and X.S. edited the manuscript.

## References

1 Louis, D. N., et al. The 2021 WHO Classification of Tumors of the Central Nervous System: a summary. Neuro Oncol 23, 1231–1251 (2021). 10.1093/neuonc/noab106

2 Stupp, R. et al. Radiotherapy plus concomitant and adjuvant temozolomide for glioblastoma. N Engl J Med 352, 987–996 (2005). 10.1056/NEJMoa043330

3 Stupp, R. et al. Effects of radiotherapy with concomitant and adjuvant temozolomide versus radiotherapy alone on survival in glioblastoma in a randomised phase III study: 5-year analysis of the EORTC-NCIC trial. Lancet Oncol 10, 459–466 (2009). 10.1016/S1470-2045(09)70025-7

4 Verhaak, R. G. et al. Integrated genomic analysis identifies clinically relevant subtypes of glioblastoma characterized by abnormalities in PDGFRA, IDH1, EGFR, and NF1. Cancer Cell 17, 98–110 (2010). 10.1016/j.ccr.2009.12.020

5 Wang, Q. et al. Tumor Evolution of Glioma-Intrinsic Gene Expression Subtypes Associates with Immunological Changes in the Microenvironment. Cancer Cell 32, 42–56 e46 (2017). 10.1016/j.ccell.2017.06.003

6 Neftel, C. et al. An Integrative Model of Cellular States, Plasticity, and Genetics for Glioblastoma. Cell 178, 835–849 e821 (2019). 10.1016/j.cell.2019.06.024

7 Suva, M. L. et al. Reconstructing and reprogramming the tumor-propagating potential of glioblastoma stem-like cells. Cell 157, 580–594 (2014). 10.1016/j.cell.2014.02.030

8 Patel, A. P. et al. Single-cell RNA-seq highlights intratumoral heterogeneity in primary glioblastoma. Science 344, 1396–1401 (2014). 10.1126/science.1254257

9 Sottoriva, A. et al. Intratumor heterogeneity in human glioblastoma reflects cancer evolutionary dynamics. Proc Natl Acad Sci U S A 110, 4009–4014 (2013). 10.1073/pnas.1219747110

10 Segerman, A. et al. Clonal Variation in Drug and Radiation Response among Glioma-Initiating Cells Is Linked to Proneural-Mesenchymal Transition. Cell Rep 17, 2994–3009 (2016). 10.1016/j.celrep.2016.11.056

11 Bhat, K. P. L. et al. Mesenchymal differentiation mediated by NF-kappaB promotes radiation resistance in glioblastoma. Cancer Cell 24, 331–346 (2013). 10.1016/j.ccr.2013.08.001

12 Wang, L. et al. A single-cell atlas of glioblastoma evolution under therapy reveals cell-intrinsic and cell-extrinsic therapeutic targets. Nat Cancer 3, 1534–1552 (2022). 10.1038/s43018-022-00475-x

13 Varn, F. S. et al. Glioma progression is shaped by genetic evolution and microenvironment interactions. Cell 185, 2184–2199 e2116 (2022). 10.1016/j.cell.2022.04.038

14 Azam, Z., To, S. T. & Tannous, B. A. Mesenchymal Transformation: The Rosetta Stone of Glioblastoma Pathogenesis and Therapy Resistance. Adv Sci (Weinh) 7, 2002015 (2020). 10.1002/advs.202002015

15 Schmitt, M. J. et al. Phenotypic Mapping of Pathologic Cross-Talk between Glioblastoma and Innate Immune Cells by Synthetic Genetic Tracing. Cancer Discov 11, 754–777 (2021). 10.1158/2159-8290.CD-20-0219

16 Baylin, S. B. & Jones, P. A. A decade of exploring the cancer epigenome - biological and translational implications. Nat Rev Cancer 11, 726–734 (2011). 10.1038/nrc3130

17 Jones, P. A. & Baylin, S. B. The epigenomics of cancer. Cell 128, 683–692 (2007). 10.1016/j.cell.2007.01.029

18 Esteller, M. Cancer epigenomics: DNA methylomes and histone-modification maps. Nat Rev Genet 8, 286–298 (2007). 10.1038/nrg2005

19 Krivtsov, A. V. & Armstrong, S. A. MLL translocations, histone modifications and leukaemia stem-cell development. Nat Rev Cancer 7, 823–833 (2007). 10.1038/nrc2253

20 Okada, Y. et al. hDOT1L links histone methylation to leukemogenesis. Cell 121, 167–178 (2005). 10.1016/j.cell.2005.02.020

21 Chesi, M. et al. The t(4;14) translocation in myeloma dysregulates both FGFR3 and a novel gene, MMSET, resulting in IgH/MMSET hybrid transcripts. Blood 92, 3025–3034 (1998).

22 Stec, I. et al. WHSC1, a 90 kb SET domain-containing gene, expressed in early development and homologous to a Drosophila dysmorphy gene maps in the Wolf-Hirschhorn syndrome critical region and is fused to IgH in t(4;14) multiple myeloma. Hum Mol Genet 7, 1071–1082 (1998). 10.1093/hmg/7.7.1071

23 Santra, M., Zhan, F., Tian, E., Barlogie, B. & Shaughnessy, J., Jr. A subset of multiple myeloma harboring the t(4;14)(p16;q32) translocation lacks FGFR3 expression but maintains an IGH/MMSET fusion transcript. Blood 101, 2374–2376 (2003). 10.1182/blood-2002-09-2801

24 Chase, A. & Cross, N. C. Aberrations of EZH2 in cancer. Clin Cancer Res 17, 2613–2618 (2011). 10.1158/1078-0432.CCR-10-2156

25 Varambally, S. et al. The polycomb group protein EZH2 is involved in progression of prostate cancer. Nature 419, 624–629 (2002). 10.1038/nature01075

26 Li, W. et al. Molecular basis of nucleosomal H3K36 methylation by NSD methyltransferases. Nature 590, 498–503 (2021). 10.1038/s41586-020-03069-8

27 Kuo, A. J. et al. NSD2 links dimethylation of histone H3 at lysine 36 to oncogenic programming. Mol Cell 44, 609–620 (2011). 10.1016/j.molcel.2011.08.042

28 Sato, K. et al. Structural basis of the regulation of the normal and oncogenic methylation of nucleosomal histone H3 Lys36 by NSD2. Nat Commun 12, 6605 (2021). 10.1038/s41467-021-26913-5

29 Poulin, M. B. et al. Transition state for the NSD2-catalyzed methylation of histone H3 lysine 36. Proc Natl Acad Sci U S A 113, 1197–1201 (2016). 10.1073/pnas.1521036113

30 Topchu, I. et al. The role of NSD1, NSD2, and NSD3 histone methyltransferases in solid tumors. Cell Mol Life Sci 79, 285 (2022). 10.1007/s00018-022-04321-2

31 Lhoumaud, P. et al. NSD2 overexpression drives clustered chromatin and transcriptional changes in a subset of insulated domains. Nat Commun 10, 4843 (2019). 10.1038/s41467-019-12811-4

32 Hudlebusch, H. R. et al. The histone methyltransferase and putative oncoprotein MMSET is overexpressed in a large variety of human tumors. Clin Cancer Res 17, 2919–2933 (2011). 10.1158/1078-0432.CCR-10-1302

33 Bennett, R. L., Swaroop, A., Troche, C. & Licht, J. D. The Role of Nuclear Receptor-Binding SET Domain Family Histone Lysine Methyltransferases in Cancer. Cold Spring Harb Perspect Med 7 (2017). 10.1101/cshperspect.a026708

34 Sengupta, D. et al. NSD2 dimethylation at H3K36 promotes lung adenocarcinoma pathogenesis. Mol Cell 81, 4481–4492 e4489 (2021). 10.1016/j.molcel.2021.08.034

35 Jeong, J. et al. NSD2 inhibitors rewire chromatin to treat lung and pancreatic cancers. Nature (2025). 10.1038/s41586-025-09299-y

36 Li, J. J. et al. NSD2 targeting reverses plasticity and drug resistance in prostate cancer. Nature (2025). 10.1038/s41586-025-09727-z

37 Aytes, A. et al. NSD2 is a conserved driver of metastatic prostate cancer progression. Nat Commun 9, 5201 (2018). 10.1038/s41467-018-07511-4

38 Ezponda, T. et al. The histone methyltransferase MMSET/WHSC1 activates TWIST1 to promote an epithelial-mesenchymal transition and invasive properties of prostate cancer. Oncogene 32, 2882–2890 (2013). 10.1038/onc.2012.297

39 Shu, S. & Polyak, K. BET Bromodomain Proteins as Cancer Therapeutic Targets. Cold Spring Harb Symp Quant Biol 81, 123–129 (2016). 10.1101/sqb.2016.81.030908

40 Xu, Y. & Vakoc, C. R. Targeting Cancer Cells with BET Bromodomain Inhibitors. Cold Spring Harb Perspect Med 7 (2017). 10.1101/cshperspect.a026674

41 Belkina, A. C. & Denis, G. V. BET domain co-regulators in obesity, inflammation and cancer. Nat Rev Cancer 12, 465–477 (2012). 10.1038/nrc3256

42 Stathis, A. & Bertoni, F. BET Proteins as Targets for Anticancer Treatment. Cancer Discov 8, 24–36 (2018). 10.1158/2159-8290.CD-17-0605

43 Pastori, C. et al. BET bromodomain proteins are required for glioblastoma cell proliferation. Epigenetics 9, 611–620 (2014). 10.4161/epi.27906

44 Tian, B. et al. BRD4 mediates NF-kappaB-dependent epithelial-mesenchymal transition and pulmonary fibrosis via transcriptional elongation. Am J Physiol Lung Cell Mol Physiol 311, L1183–L1201 (2016). 10.1152/ajplung.00224.2016

45 Serresi, M. et al. Functional antagonism of chromatin modulators regulates epithelial-mesenchymal transition. Sci Adv 7 (2021). 10.1126/sciadv.abd7974

46 de Jong, G. et al. A spatiotemporal cancer cell trajectory underlies glioblastoma heterogeneity. Nature (2026). 10.1038/s41586-026-11234-8

47 Bailey, M. H. et al. Comprehensive Characterization of Cancer Driver Genes and Mutations. Cell 174, 1034–1035 (2018). 10.1016/j.cell.2018.07.034

48 Alexandrov, L. B. et al. Signatures of mutational processes in human cancer. Nature 500, 415–421 (2013). 10.1038/nature12477

49 Wang, L. et al. The Phenotypes of Proliferating Glioblastoma Cells Reside on a Single Axis of Variation. Cancer Discov 9, 1708–1719 (2019). 10.1158/2159-8290.CD-19-0329

50 Sun, X. et al. BRD8 maintains glioblastoma by epigenetic reprogramming of the p53 network. Nature 613, 195–202 (2023). 10.1038/s41586-022-05551-x

51 Lu, B. et al. A Transcription Factor Addiction in Leukemia Imposed by the MLL Promoter Sequence. Cancer Cell 34, 970–981 e978 (2018). 10.1016/j.ccell.2018.10.015

52 Shi, J. et al. Discovery of cancer drug targets by CRISPR-Cas9 screening of protein domains. Nat Biotechnol 33, 661–667 (2015). 10.1038/nbt.3235

53 Brennan, C. W. et al. The somatic genomic landscape of glioblastoma. Cell 155, 462–477 (2013). 10.1016/j.cell.2013.09.034

54 Louis, D. N., et al. The 2016 World Health Organization Classification of Tumors of the Central Nervous System: a summary. Acta Neuropathol 131, 803–820 (2016). 10.1007/s00401-016-1545-1

55 Haase, S. et al. Mutant ATRX: uncovering a new therapeutic target for glioma. Expert Opin Ther Targets 22, 599–613 (2018). 10.1080/14728222.2018.1487953

56 Vadla, R. et al. BRD2 Bromodomain-Mediated Regulation of Cell State Plasticity Modulates Therapy Response in Glioblastoma. Neuro Oncol (2025). 10.1093/neuonc/noaf169

57 Xie, Q. et al. Multi-omics analysis identifies glioblastoma dependency on H3K9me3 methyltransferase activity. NPJ Precis Oncol 9, 78 (2025). 10.1038/s41698-025-00829-5

58 Iwano, S. et al. Single-cell bioluminescence imaging of deep tissue in freely moving animals. Science 359, 935–939 (2018). 10.1126/science.aaq1067

59 Yang, Y. et al. Gene knockout inference with variational graph autoencoder learning single-cell gene regulatory networks. Nucleic Acids Res 51, 6578–6592 (2023). 10.1093/nar/gkad450

60 Chen, L. et al. Phosphocreatine Promotes Epigenetic Reprogramming to Facilitate Glioblastoma Growth Through Stabilizing BRD2. Cancer Discov 14, 1547–1565 (2024). 10.1158/2159-8290.CD-23-1348

61 Berardi, A. et al. The C-terminal PHDVC5HCH tandem domain of NSD2 is a combinatorial reader of unmodified H3K4 and tri-methylated H3K27 that regulates transcription of cell adhesion genes in multiple myeloma. Nucleic Acids Res 53 (2025). 10.1093/nar/gkae1121

62 Huang, Z. et al. NSD2 is recruited through its PHD domain to oncogenic gene loci to drive multiple myeloma. Cancer Res 73, 6277–6288 (2013). 10.1158/0008-5472.CAN-13-1000

63 Janssen, J. et al. Statescope: an integrative deconvolution framework for discovering cell states in tumors. Nat Commun 17 (2026). 10.1038/s41467-026-74997-8

64 Zhao, Z. et al. Chinese Glioma Genome Atlas (CGGA): A Comprehensive Resource with Functional Genomic Data from Chinese Glioma Patients. Genomics Proteomics Bioinformatics 19, 1–12 (2021). 10.1016/j.gpb.2020.10.005

65 Lu, B. et al. Induction of INKIT by Viral Infection Negatively Regulates Antiviral Responses through Inhibiting Phosphorylation of p65 and IRF3. Cell Host Microbe 22, 86–98 e84 (2017). 10.1016/j.chom.2017.06.013

66 Wolf, F. A., Angerer, P. & Theis, F. J. SCANPY: large-scale single-cell gene expression data analysis. Genome Biol 19, 15 (2018). 10.1186/s13059-017-1382-0

67 Greenwald, A. C. et al. Integrative spatial analysis reveals a multi-layered organization of glioblastoma. Cell 187, 2485–2501 e2426 (2024). 10.1016/j.cell.2024.03.029

68 Subramanian, A. et al. Gene set enrichment analysis: a knowledge-based approach for interpreting genome-wide expression profiles. Proc Natl Acad Sci U S A 102, 15545–15550 (2005). 10.1073/pnas.0506580102

69 Fang, Z., Liu, X. & Peltz, G. GSEApy: a comprehensive package for performing gene set enrichment analysis in Python. Bioinformatics 39 (2023). 10.1093/bioinformatics/btac757

70 Gene Ontology, C., et al. The Gene Ontology knowledgebase in 2023. Genetics 224 (2023). 10.1093/genetics/iyad031

71 Liberzon, A. et al. The Molecular Signatures Database (MSigDB) hallmark gene set collection. Cell Syst 1, 417–425 (2015). 10.1016/j.cels.2015.12.004

72 Benjamini Y, H. Y. Controlling the False Discovery Rate: A Practical and Powerful Approach to Multiple Testing. J R Stat Soc Ser B (Methodol) 57, 289–300 (1995). doi:10.1111/j.2517-6161.1995.tb02031.x

73 Biancalani, T. et al. Deep learning and alignment of spatially resolved single-cell transcriptomes with Tangram. Nat Methods 18, 1352–1362 (2021). 10.1038/s41592-021-01264-7

74 Street, K. et al. Slingshot: cell lineage and pseudotime inference for single-cell transcriptomics. BMC Genomics 19, 477 (2018). 10.1186/s12864-018-4772-0

75 Traag, V. A., Waltman, L. & van Eck, N. J. From Louvain to Leiden: guaranteeing well-connected communities. Sci Rep 9, 5233 (2019). 10.1038/s41598-019-41695-z

76 Hanzelmann, S., Castelo, R. & Guinney, J. GSVA: gene set variation analysis for microarray and RNA-seq data. BMC Bioinformatics 14, 7 (2013). 10.1186/1471-2105-14-7

77 T., H. maxstat: Maximally Selected Rank Statistics [software]. CRAN. doi:10.32614/CRAN.package.maxstat

78 Wu, T. et al. clusterProfiler 4.0: A universal enrichment tool for interpreting omics data. Innovation (Camb) 2, 100141 (2021). 10.1016/j.xinn.2021.100141

79 Li, B. & Dewey, C. N. RSEM: accurate transcript quantification from RNA-Seq data with or without a reference genome. BMC Bioinformatics 12, 323 (2011). 10.1186/1471-2105-12-323

80 Love, M. I., Huber, W. & Anders, S. Moderated estimation of fold change and dispersion for RNA-seq data with DESeq2. Genome Biol 15, 550 (2014). 10.1186/s13059-014-0550-8

81 Langmead, B. & Salzberg, S. L. Fast gapped-read alignment with Bowtie 2. Nat Methods 9, 357–359 (2012). 10.1038/nmeth.1923

82 Feng, J., Liu, T., Qin, B., Zhang, Y. & Liu, X. S. Identifying ChIP-seq enrichment using MACS. Nat Protoc 7, 1728–1740 (2012). 10.1038/nprot.2012.101

83 Kent, W. J. et al. The human genome browser at UCSC. Genome Res 12, 996–1006 (2002). 10.1101/gr.229102

