## Supplementary Figures and legends for "Epigenetic Cooperation between NSD2 and BRD2 Drives Malignant Cell States in Glioblastoma"

### Supplementary Figure legends

**Fig. S1**. **Molecular characterization of the NPC/MES hybrid state in GBM**. (A) State-associated marker expression and functional enrichment across nine malignant cell states. The heatmap shows state-average expression of selected marker genes, standardized by gene across states. Marker groups C1-C9 correspond to the nine annotated states. Selected genes are labeled. Left panels show individual gene-expression profiles in gray and median profiles in red; right panels show selected enriched Gene Ontology biological processes. (B) Heatmap showing the enrichment of epigenetic regulatory programs across nine malignant cell states. Colors indicate normalized enrichment scores (NES), and dots denote BH-adjusted $p < 0.05$. Median inferred CNV signal and proliferative fraction are shown as Z scores across states. (C) Violin plots showing the distribution of *NSD2* expression across the nine malignant cell states. (D) Expression of canonical NPC, MES injury/ECM, MES hypoxia, and candidate hybrid-state markers across NPC1, NPC2, NPC/MES, and MES cells. Dot size indicates the percentage of expressing cells, and color represents gene-wise standardized mean expression. (E) Joint distribution of donor-standardized NPC and MES program scores across malignant nuclei assigned to the NPC1, NPC2, NPC/MES, and MES states. Shading indicates cell density on a logarithmic scale. (F) Density contours showing the distribution of NPC and MES program scores for each state. (G-L) Comparison of doublet scores (G), total UMI counts (H), numbers of detected genes (I), mitochondrial transcript fractions (J), mean absolute inferred CNV signals across chromosomes 7 and 10 (K), and Pearson correlations with donor-specific reference CNV profiles (L) across the four malignant states.

**Fig. S2**. ***NSD2* expression dynamics and CNV-based clonal analysis in GBM**. (A, B) Slingshot-inferred connectivity among malignant states without a specified root (A) and with OPC specified as the root (B). Node colors indicate cell states, node sizes reflect cell abundance, and edges indicate inferred connectivity. (C) Transcriptome-inferred CNV profiles of AT15 cells belonging to the OPC, NPC1/OPC, NPC1, and NPC/MES states. The upper heatmap shows smoothed relative CNV signals across chromosomes 1-22, with cells ordered by inferred CNV clone and transcriptional state. Sidebars indicate clone and state assignments. The lower heatmap shows the mean CNV profile of each inferred clone. Red and blue indicate positive and negative relative CNV signals, respectively. (D, E) Smoothed *NSD2* expression (D) and the fraction of cells with detectable *NSD2* (E) along the Slingshot-inferred OPC-NPC/MES trajectory. (F-I) Smoothed activities of the NPC program (F), OPC program (G), Hallmark mesenchymal-associated EMT-like program (H), and Verhaak GBM mesenchymal signature (I) along the same trajectory.

**Fig. S3**. **NSD2 is a prominent epigenetic vulnerability in GBM.** (A) Heatmap showing the results of domain-focused CRISPR screens targeting epigenetic regulators across a panel of cancer cell lines, including GBM, lung cancer, rhabdomyosarcoma, leukemia, pancreatic cancer, and liver cancer. Selected protein domains are grouped into GBM-specific dependencies and pan-essential dependencies, alongside positive and negative controls. Color intensity represents the $Log_2$ fold change (FC) in sgRNA abundance, with darker blue indicating stronger depletion and greater dependency. (B) Schematic representation of the sgRNA expression vector (top) and CRISPR targeting strategy for the introns of NSD2 (bottom). Orange arrows indicate sgRNA target sites within the intron regions. U6, RNA polymerase III promoter; EFS, short EF1α promoter; GFP, green fluorescent protein; Neo, neomycin resistance gene. (C, D) Cellular competition-based GFP dropout assays of sgNeg, sgCDK1, sg1, and sg2 in the indicated GBM cell lines. A GFP reporter is linked to sgRNA expression, and the percentage of independent replicates (normalized to P0, n=3 biologically independent samples) was shown as the mean ± S.D. at the indicated time points. P0 refers to day 3 post-infection. (E) Sanger sequencing chromatograms confirming the introduction of synonymous mutations into the sgRNA-targeting sequences of NSD2 to generate CRISPR-resistant NSD2 constructs (sgNSD2_2_CR and sgNSD2_6_CR). (F, G) Cellular competition-based GFP dropout assays of sgNeg, sgCDK1, sgNSD2_2, and sgNSD2_6 in indicated GBM cells expressing Ctrl or CRISPR-resistant NSD2 cDNAs (sgNSD2_2_CR or sgNSD2_6_CR). Plotted is the mean ± S.D. (normalized to P0, n=3 biologically independent samples). (H) GFP dropout assays of shNSD2_1/2, with shScramble as a negative control and shRPA3 as a positive control. A GFP reporter is linked to sgRNA expression. Plotted is the mean ± S.D. (normalized to P0, n=3 biologically independent samples).

**Fig. S4**. **NSD2 sustains proliferation and mesenchymal transcriptional programs in GBM**. (A) Sensitivity of patient-derived malignant-state signatures to virtual NSD2 depletion. Dot position and color indicate permutation Z scores, and dot size represents $-\text{Log}_{10}$ (FDR). The NPC/MES-exclusive signature comprises NPC/MES markers absent from the NPC1, NPC2, and MES marker sets. (B) Virtual sensitivity and experimental expression changes for selected mesenchymal/extracellular matrix (MES/ECM)-associated genes. The left column shows virtual NSD2-depletion sensitivity percentiles; the two right columns show $\text{Log}_2$ fold changes following NSD2 depletion in A382 and GSC23 cells relative to sgNeg controls. (C) Enrichment of nine patient-derived malignant-state signatures in A382 and GSC23 RNA-seq samples. Colors and numbers indicate permutation-based enrichment Z scores, calculated by comparing within-sample expression ranks of signature genes with those of size-matched random gene sets. Sidebars indicate cell line and perturbation; the NPC/MES signature is outlined in purple. (D, E) Gene ontology analyses of both up- and down-regulated gene signatures enriched following NSD2 depletion in A382 GBM cells.

**Fig. S5**. **Proximity proteomics identifies NSD2-associated chromatin regulatory networks**. (A) Immunoblot analysis of Flag-tagged NSD2 expression following induction with increasing concentrations of doxycycline (Dox; 0, 5, 10, and 20 μg/mL). HSC70 served as a loading control. (B) Immunoblot analysis of N- and C-terminally BioID2-tagged NSD2 expression following doxycycline (Dox) induction in the presence or absence of biotin. HSC70 served as a loading control. (C) Venn diagram showing the overlap of high-confidence NSD2-associated proteins identified across all three biological replicates of both N- and C-terminally BioID2-tagged NSD2. (D, E) Gene Ontology (GO) biological process (D) and molecular pathway (E) enrichment analyses of the 245 high-confidence NSD2-associated proteins consistently identified across all three biological replicates of both N- and C-terminally BioID2-tagged NSD2.

**Fig. S6**. **NSD2 and BRD2 co-regulate mesenchymal-associated transcription networks**. (A) Bar graph showing domain-focused CRISPR screen results across NSD2, BRD2, BRD3, BRD4, and BRDT. (B-G) GSEA plots of up-regulated gene signature upon NSD2 depletion (sgNSD2_Up_100) in BRD2 depleted (sgBRD2) A382 (B) and GSC23 (F) cells, up-regulated gene signature upon BRD2 depletion (sgBRD2_Up_100) in NSD2 depleted (sgNSD2) A382 (C) and GSC23 (G) cells, down-regulated gene signature upon NSD2 depletion (sgNSD2_Down_100) in BRD2 depleted (sgBRD2) A382 (D) cells, and down-regulated gene signature upon BRD2 depletion (sgBRD2_Down_100) in NSD2 depleted (sgNSD2) A382 (E) cells. (H, I) GSEA enrichment of Verhaak_GBM_mesenchymal signature following BRD2 depletion in A382 and GSC23 cells. (J) Pie chart showing genomic distribution of high-confidence BRD2 peaks identified by CUT&Tag profiling in A382 cells. (K) Box-and-whisker plots comparing transcriptional changes ($Log_2$ fold change in RNA-seq signal) of BRD2-bound and unbound genomic regions following BRD2 depletion in A382 cells. The $p$ value was determined using the Wilcoxon test.

**Fig. S7**. **NSD2 maintains mesenchymal transcriptional programs by regulating BRD2 protein homeostasis.** (A) Co-IP analysis to map the individual NSD2 domains required for its association with BRD2. HA-tagged BRD2 was co-expressed with Flag-tagged full-length NSD2 or the indicated domain deletion mutants lacking individual functional domains, including the PWWP domains (dPWWP1 and dPWWP2), high-mobility group domain (dHMG), plant homeodomain zinc fingers (dPHD1-5), and catalytic SET domain (dSET). Flag immunoprecipitates were analyzed by immunoblotting with anti-HA and anti-Flag antibodies. HSC70 served as a loading control for the input samples. (B, C) FPKM (Fragments Per Kilobase of transcript per Million mapped fragments) of *BRD2* and *NSD2* transcripts in NSD2 (sgNSD2) or BRD2 (sgBRD2) depleted A382 and GSC23 cells comparing to control (sgNeg), respectively. (D) RT-qPCR analysis of MES-associated gene expression in A382 cells under four conditions: negative control (sgNeg), NSD2 depletion (sgNSD2), ectopic BRD2 expression (sgNeg + BRD2), and NSD2 depletion with ectopic BRD2 expression (sgNSD2 + BRD2). Relative gene expression was normalized to *GAPDH*. Data are from three independent biological replicates.

**Fig. S8**. **Elevated *NSD2* and *BRD2* expression characterizes the NPC/MES hybrid program associated with poor survival in GBM**. (A, B) GO Hallmark pathways (A) and Biological Process terms (B) enriched among genes upregulated in Pure-like or Hybrid-like tumors in the TCGA-GBM cohorts. (C-E) GO Hallmark pathways (C, D) and Biological Process terms (E) enriched among genes upregulated in Pure-like or Hybrid-like tumors in the CGGA cohorts. (F, G) *NSD2* and *BRD2* expression in Pure-like and Hybrid-like tumors from the CGGA cohorts.

**Fig. S1**.

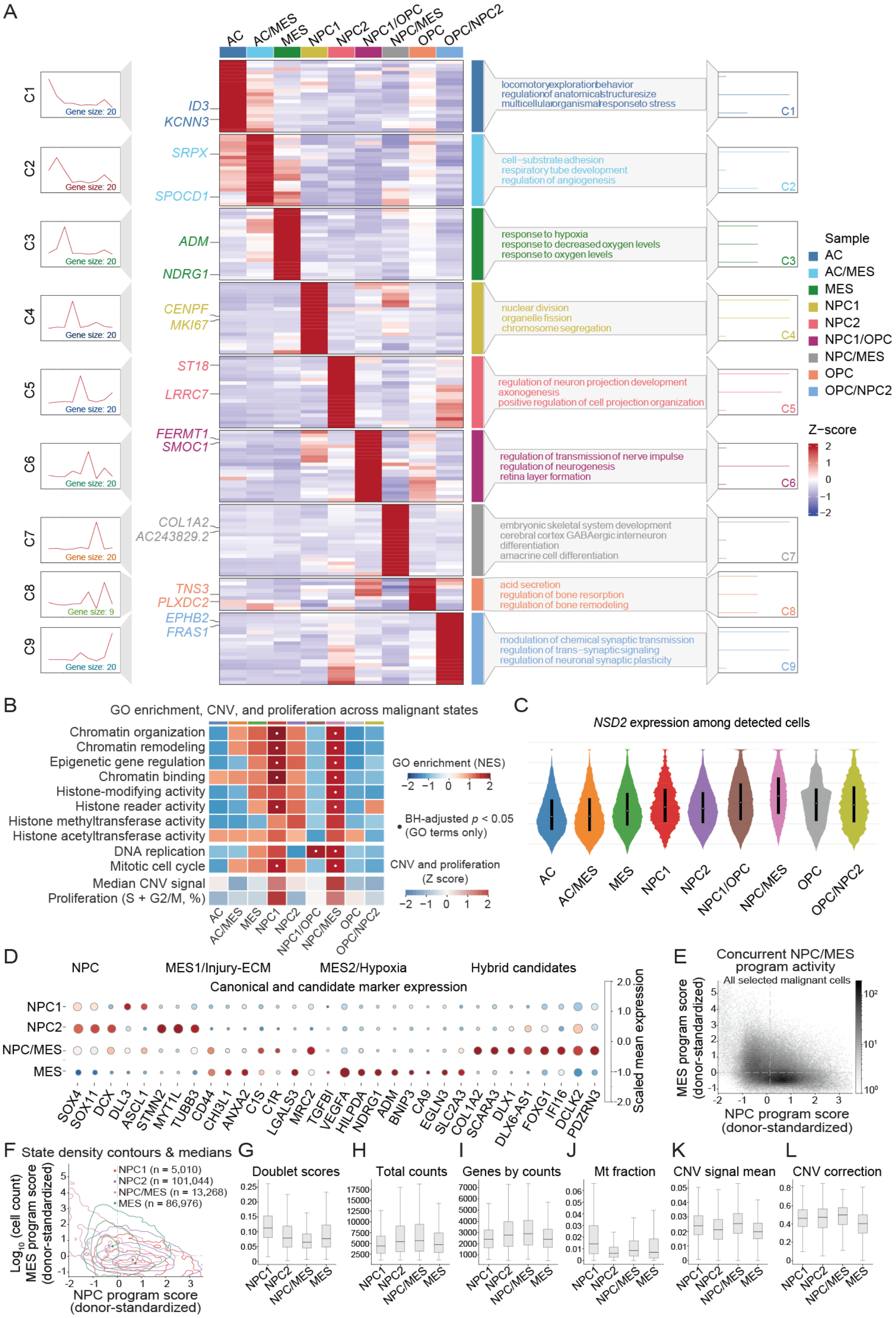


A
AC
AC/MES
MES
NPC1
NPC2
NPC1/OPC
NPC/MES
OPC
OPC/NPC2
C1
Gene size: 20
ID3
KCNN3
locomotory exploration behavior
regulation of anatomical structure size
multicellular organismal response to stress
C1
C2
Gene size: 20
SRPX
SPOCD1
cell−substrate adhesion
respiratory tube development
regulation of angiogenesis
C2
C3
Gene size: 20
ADM
NDRG1
response to hypoxia
response to decreased oxygen levels
response to oxygen levels
C3
C4
Gene size: 20
CENPF
MKI67
nuclear division
organelle fission
chromosome segregation
C4
C5
Gene size: 20
ST18
LRRC7
regulation of neuron projection development
axonogenesis
positive regulation of cell projection organization
C5
C6
Gene size: 20
FERMT1
SMOC1
regulation of transmission of nerve impulse
regulation of neurogenesis
retina layer formation
C6
C7
Gene size: 20
COL1A2
AC243829.2
embryonic skeletal system development
cerebral cortex GABAergic interneuron differentiation
amacrine cell differentiation
C7
C8
Gene size: 9
TNS3
PLXDC2
acid secretion
regulation of bone resorption
regulation of bone remodeling
C8
C9
Gene size: 20
EPHB2
FRAS1
modulation of chemical synaptic transmission
regulation of trans−synaptic signaling
regulation of neuronal synaptic plasticity
C9
Sample
AC
AC/MES
MES
NPC1
NPC2
NPC1/OPC
NPC/MES
OPC
OPC/NPC2
Z−score
2
1
0
−1
−2
B
GO enrichment, CNV, and proliferation across malignant states
Chromatin organization
Chromatin remodeling
Epigenetic gene regulation
Chromatin binding
Histone-modifying activity
Histone reader activity
Histone methyltransferase activity
Histone acetyltransferase activity
DNA replication
Mitotic cell cycle
Median CNV signal
Proliferation (S + G2/M, %)
AC
AC/MES
MES
NPC1
NPC2
NPC1/OPC
NPC/MES
OPC
OPC/NPC2
GO enrichment (NES)
−2 −1 0 1 2
BH-adjusted $p < 0.05$ (GO terms only)
CNV and proliferation (Z score)
−2 −1 0 1 2
C
NSD2 expression among detected cells
AC
AC/MES
MES
NPC1
NPC2
NPC1/OPC
NPC/MES
OPC
OPC/NPC2
D
NPC
MES1/Injury-ECM
MES2/Hypoxia
Hybrid candidates
Canonical and candidate marker expression
NPC1
NPC2
NPC/MES
MES
SOX4
SOX11
DCX
DLL3
ASCL1
STMN2
MYT1L
TUBB3
CD44
CHI3L1
ANXA2
C1S
C1R
LGALS3
MRC2
TGFBI
VEGFA
HILPDA
NDRG1
ADM
BNIP3
CA9
EGLN3
SLC2A3
COL1A2
SCARA3
DLX1
DLX6-AS1
FOXG1
IFI16
DCLK2
PDZRN3
Scaled mean expression
2.0
1.0
0.0
−1.0
−2.0
E
Concurrent NPC/MES program activity
All selected malignant cells
MES program score (donor-standardized)
5 4 3 2 1 0 -1
-2 -1 0 1 2 3
NPC program score (donor-standardized)
$10^2$
$10^1$
$10^0$
F
State density contours & medians
$Log_{10}$ (cell count)
MES program score (donor-standardized)
5 4 3 2 1 0 -1
-2 -1 0 1 2 3
NPC program score (donor-standardized)
NPC1 (n = 5,010)
NPC2 (n = 101,044)
NPC/MES (n = 13,268)
MES (n = 86,976)
G
Doublet scores
0.25 0.20 0.15 0.10 0.05 0
NPC1 NPC2 NPC/MES MES
H
Total counts
17500 15000 12500 10000 7500 5000 2500
NPC1 NPC2 NPC/MES MES
I
Genes by counts
7000 6000 5000 4000 3000 2000 1000
NPC1 NPC2 NPC/MES MES
J
Mt fraction
0.06 0.05 0.04 0.03 0.02 0.01 0
NPC1 NPC2 NPC/MES MES
K
CNV signal mean
0.05 0.04 0.03 0.02 0.01 0
NPC1 NPC2 NPC/MES MES
L
CNV correction
0.8 0.6 0.4 0.2 0
NPC1 NPC2 NPC/MES MES

### Fig. S2

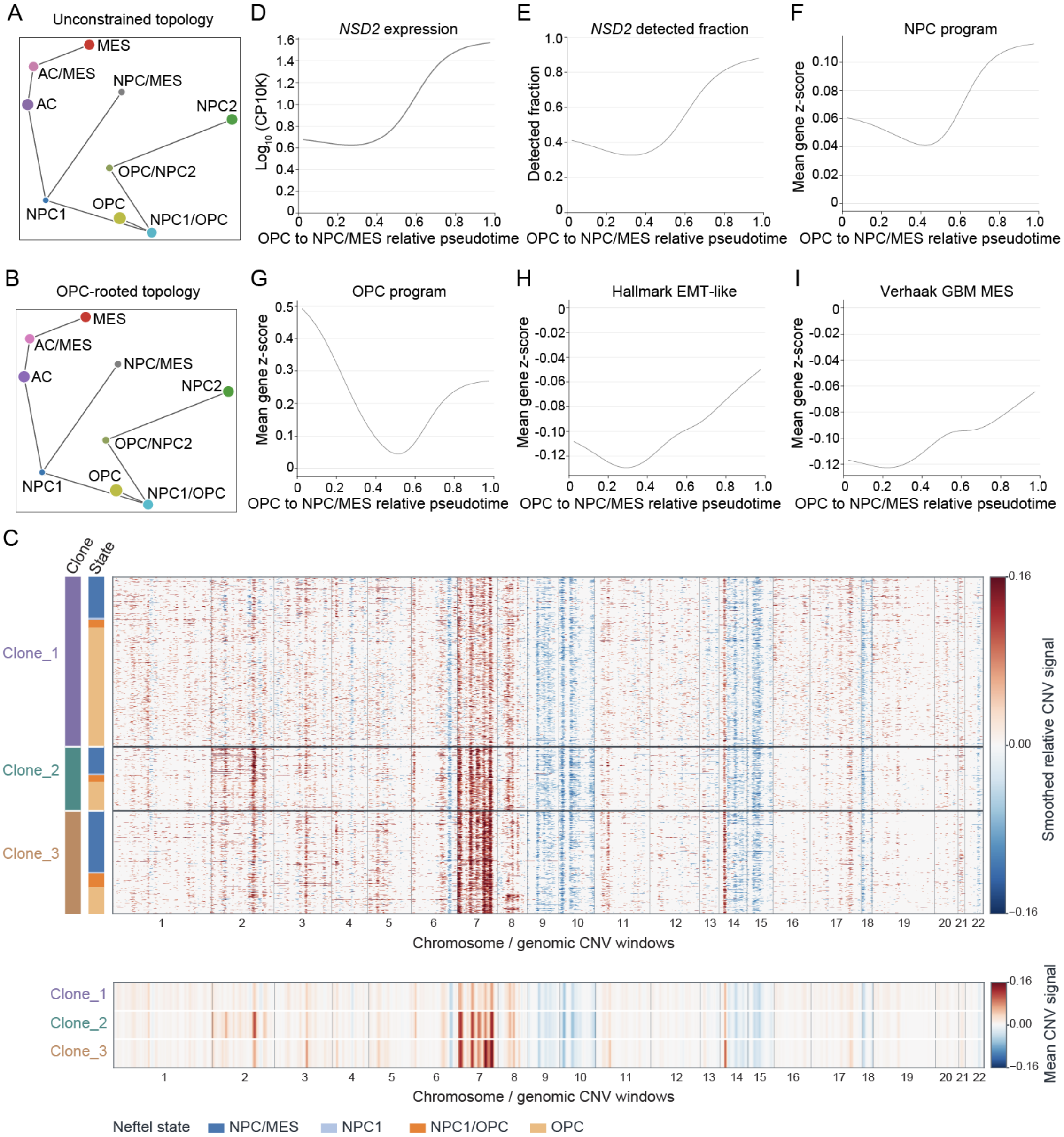

A
Unconstrained topology
MES
AC/MES
NPC/MES
AC
NPC2
OPC/NPC2
NPC1
OPC
NPC1/OPC
D
*NSD2* expression
$Log_{10}$ (CP10K)
1.6
1.4
1.2
1.0
0.8
0.6
0.4
0.2
0
0 0.2 0.4 0.6 0.8 1.0
OPC to NPC/MES relative pseudotime
E
*NSD2* detected fraction
Detected fraction
1.0
0.8
0.6
0.4
0.2
0
0 0.2 0.4 0.6 0.8 1.0
OPC to NPC/MES relative pseudotime
F
NPC program
Mean gene z-score
0.10
0.08
0.06
0.04
0.02
0
0 0.2 0.4 0.6 0.8 1.0
OPC to NPC/MES relative pseudotime
B
OPC-rooted topology
MES
AC/MES
NPC/MES
AC
NPC2
OPC/NPC2
NPC1
OPC
NPC1/OPC
G
OPC program
Mean gene z-score
0.5
0.4
0.3
0.2
0.1
0
0 0.2 0.4 0.6 0.8 1.0
OPC to NPC/MES relative pseudotime
H
Hallmark EMT-like
Mean gene z-score
0
-0.02
-0.04
-0.06
-0.08
-0.10
-0.12
0 0.2 0.4 0.6 0.8 1.0
OPC to NPC/MES relative pseudotime
I
Verhaak GBM MES
Mean gene z-score
0
-0.02
-0.04
-0.06
-0.08
-0.10
-0.12
0 0.2 0.4 0.6 0.8 1.0
OPC to NPC/MES relative pseudotime
C
Clone
State
Clone_1
Clone_2
Clone_3
1 2 3 4 5 6 7 8 9 10 11 12 13 14 15 16 17 18 19 20 21 22
Chromosome / genomic CNV windows
0.16
0.00
−0.16
Smoothed relative CNV signal
Clone_1
Clone_2
Clone_3
1 2 3 4 5 6 7 8 9 10 11 12 13 14 15 16 17 18 19 20 21 22
Chromosome / genomic CNV windows
0.16
0.00
−0.16
Mean CNV signal
Neftel state
NPC/MES
NPC1
NPC1/OPC
OPC

### Fig. S3

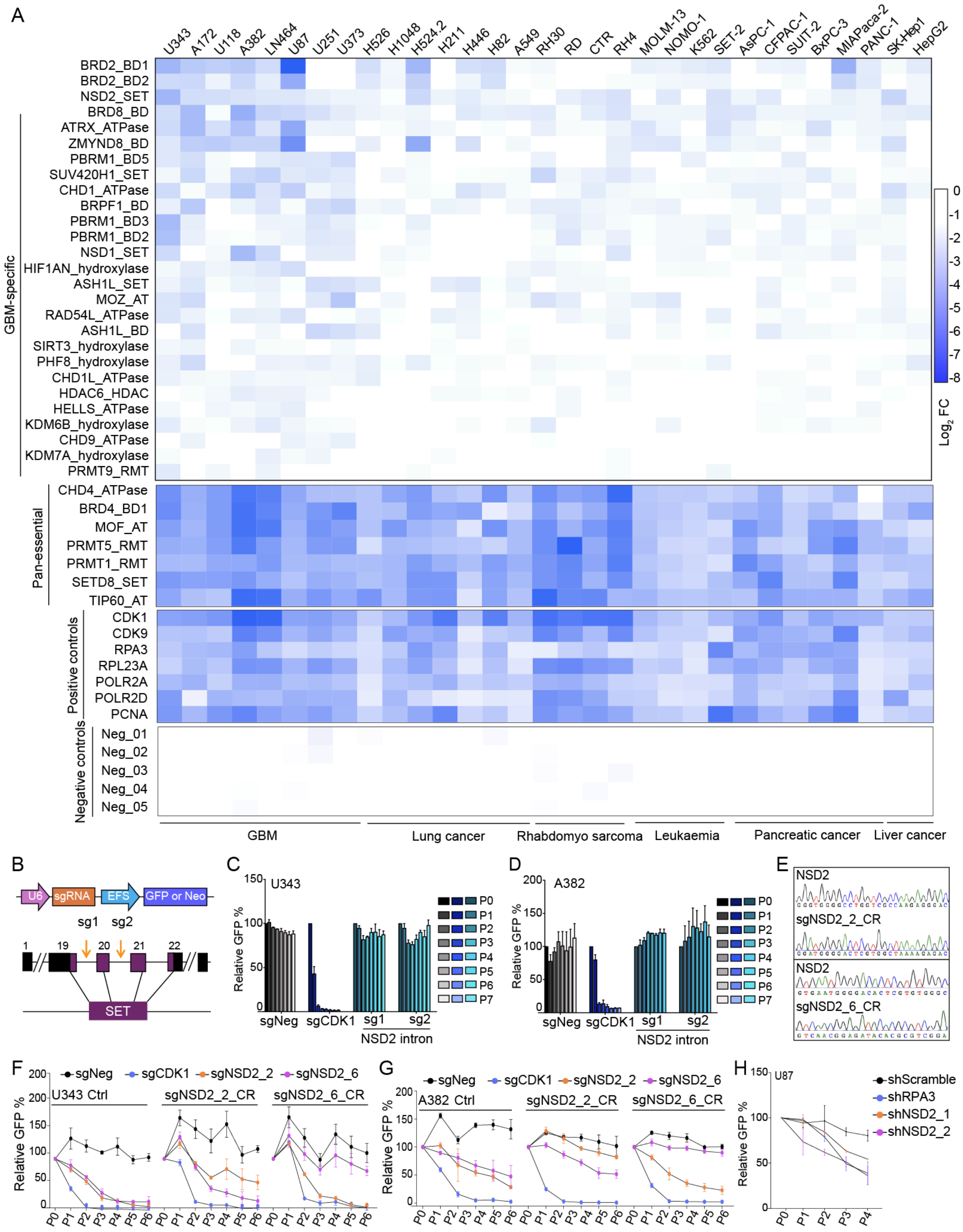

A
U343
A172
U118
A382
LN464
U87
U251
U373
H526
H1048
H524.2
H211
H446
H82
A549
RH30
RD
CTR
RH4
MOLM-13
NOMO-1
K562
SET-2
AsPC-1
CFPAC-1
SUIT-2
BxPC-3
MIAPaca-2
PANC-1
SK-Hep1
HepG2
BRD2_BD1
BRD2_BD2
NSD2_SET
GBM-specific
BRD8_BD
ATRX_ATPase
ZMYND8_BD
PBRM1_BD5
SUV420H1_SET
CHD1_ATPase
BRPF1_BD
PBRM1_BD3
PBRM1_BD2
NSD1_SET
HIF1AN_hydroxylase
ASH1L_SET
MOZ_AT
RAD54L_ATPase
ASH1L_BD
SIRT3_hydroxylase
PHF8_hydroxylase
CHD1L_ATPase
HDAC6_HDAC
HELLS_ATPase
KDM6B_hydroxylase
CHD9_ATPase
KDM7A_hydroxylase
PRMT9_RMT
Pan-essential
CHD4_ATPase
BRD4_BD1
MOF_AT
PRMT5_RMT
PRMT1_RMT
SETD8_SET
TIP60_AT
Positive controls
CDK1
CDK9
RPA3
RPL23A
POLR2A
POLR2D
PCNA
Negative controls
Neg_01
Neg_02
Neg_03
Neg_04
Neg_05
0
-1
-2
-3
-4
-5
-6
-7
-8
$Log_2$ FC
GBM
Lung cancer
Rhabdomyo sarcoma
Leukaemia
Pancreatic cancer
Liver cancer
B
U6
sgRNA
EFS
GFP or Neo
sg1
sg2
1
19
20
21
22
SET
C
U343
Relative GFP %
150
100
50
0
sgNeg
sgCDK1
sg1
sg2
NSD2 intron
P0
P1
P2
P3
P4
P5
P6
P7
D
A382
Relative GFP %
200
150
100
50
0
sgNeg
sgCDK1
sg1
sg2
NSD2 intron
P0
P1
P2
P3
P4
P5
P6
P7
E
NSD2
GGGTGGGGCCTGGTCGCCAAGAGGGAC
sgNSD2_2_CR
GGATGGGGACTCGTGGCTAAAAGAGAC
NSD2
GTGAATGGGGACACTCGTGTGGGC
sgNSD2_6_CR
GTCAACGGAGATACACGCGTCGGA
F
sgNeg
sgCDK1
sgNSD2_2
sgNSD2_6
Relative GFP %
200
200
150
100
50
0
U343 Ctrl
sgNSD2_2_CR
sgNSD2_6_CR
P0 P1 P2 P3 P4 P5 P6
P0 P1 P2 P3 P4 P5 P6
P0 P1 P2 P3 P4 P5 P6
G
sgNeg
sgCDK1
sgNSD2_2
sgNSD2_6
Relative GFP %
200
150
100
50
0
A382 Ctrl
sgNSD2_2_CR
sgNSD2_6_CR
P0 P1 P2 P3 P4 P5 P6
P0 P1 P2 P3 P4 P5 P6
P0 P1 P2 P3 P4 P5 P6
H
U87
Relative GFP %
150
100
50
0
P0 P1 P2 P3 P4
shScramble
shRPA3
shNSD2_1
shNSD2_2

### Fig. S4

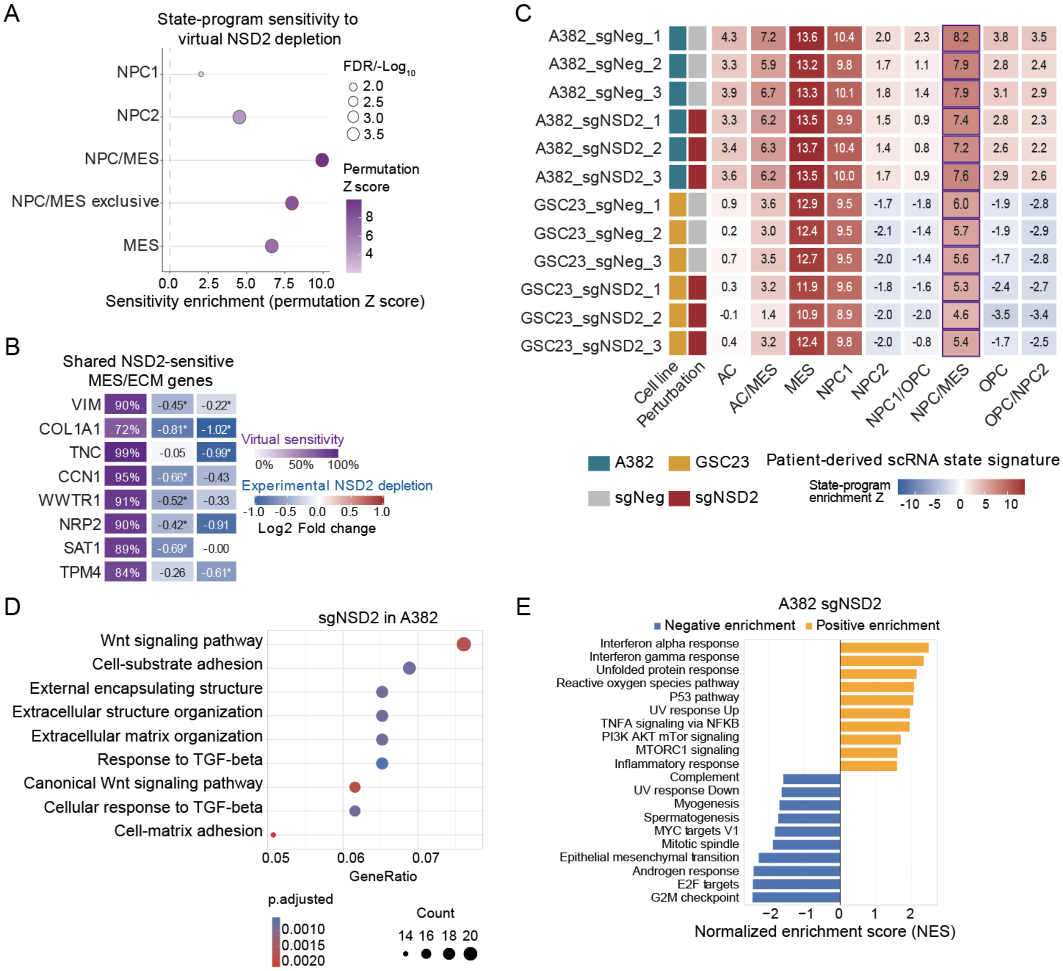


A
State-program sensitivity to virtual NSD2 depletion
NPC1
NPC2
NPC/MES
NPC/MES exclusive
MES
0.0 2.5 5.0 7.5 10.0
Sensitivity enrichment (permutation Z score)
FDR/-Log$_{10}$
2.0
2.5
3.0
3.5
Permutation Z score
8
6
4
B
Shared NSD2-sensitive MES/ECM genes
VIM 90% -0.45* -0.22*
COL1A1 72% -0.81* -1.02*
TNC 99% -0.05 -0.99*
CCN1 95% -0.66* -0.43
WWTR1 91% -0.52* -0.33
NRP2 90% -0.42* -0.91
SAT1 89% -0.69* -0.00
TPM4 84% -0.26 -0.61*
Virtual sensitivity
0% 50% 100%
Experimental NSD2 depletion
-1.0 -0.5 0.0 0.5 1.0
Log2 Fold change
C
A382_sgNeg_1 4.3 7.2 13.6 10.4 2.0 2.3 8.2 3.8 3.5
A382_sgNeg_2 3.3 5.9 13.2 9.8 1.7 1.1 7.9 2.8 2.4
A382_sgNeg_3 3.9 6.7 13.3 10.1 1.8 1.4 7.9 3.1 2.9
A382_sgNSD2_1 3.3 6.2 13.5 9.9 1.5 0.9 7.4 2.8 2.3
A382_sgNSD2_2 3.4 6.3 13.7 10.4 1.4 0.8 7.2 2.6 2.2
A382_sgNSD2_3 3.6 6.2 13.5 10.0 1.7 0.9 7.6 2.9 2.6
GSC23_sgNeg_1 0.9 3.6 12.9 9.5 -1.7 -1.8 6.0 -1.9 -2.8
GSC23_sgNeg_2 0.2 3.0 12.4 9.5 -2.1 -1.4 5.7 -1.9 -2.9
GSC23_sgNeg_3 0.7 3.5 12.7 9.5 -2.0 -1.4 5.6 -1.7 -2.8
GSC23_sgNSD2_1 0.3 3.2 11.9 9.6 -1.8 -1.6 5.3 -2.4 -2.7
GSC23_sgNSD2_2 -0.1 1.4 10.9 8.9 -2.0 -2.0 4.6 -3.5 -3.4
GSC23_sgNSD2_3 0.4 3.2 12.4 9.8 -2.0 -0.8 5.4 -1.7 -2.5
Cell line
Perturbation
AC
AC/MES
MES
NPC1
NPC2
NPC1/OPC
NPC/MES
OPC
OPC/NPC2
A382
GSC23
sgNeg
sgNSD2
Patient-derived scRNA state signature
State-program enrichment Z
-10 -5 0 5 10
D
sgNSD2 in A382
Wnt signaling pathway
Cell-substrate adhesion
External encapsulating structure
Extracellular structure organization
Extracellular matrix organization
Response to TGF-beta
Canonical Wnt signaling pathway
Cellular response to TGF-beta
Cell-matrix adhesion
0.05 0.06 0.07
GeneRatio
p.adjusted
0.0010
0.0015
0.0020
Count
14 16 18 20
E
A382 sgNSD2
Negative enrichment
Positive enrichment
Interferon alpha response
Interferon gamma response
Unfolded protein response
Reactive oxygen species pathway
P53 pathway
UV response Up
TNFA signaling via NFKB
PI3K AKT mTor signaling
MTORC1 signaling
Inflammatory response
Complement
UV response Down
Myogenesis
Spermatogenesis
MYC targets V1
Mitotic spindle
Epithelial mesenchymal transition
Androgen response
E2F targets
G2M checkpoint
−2 −1 0 1 2
Normalized enrichment score (NES)

### Fig. S5

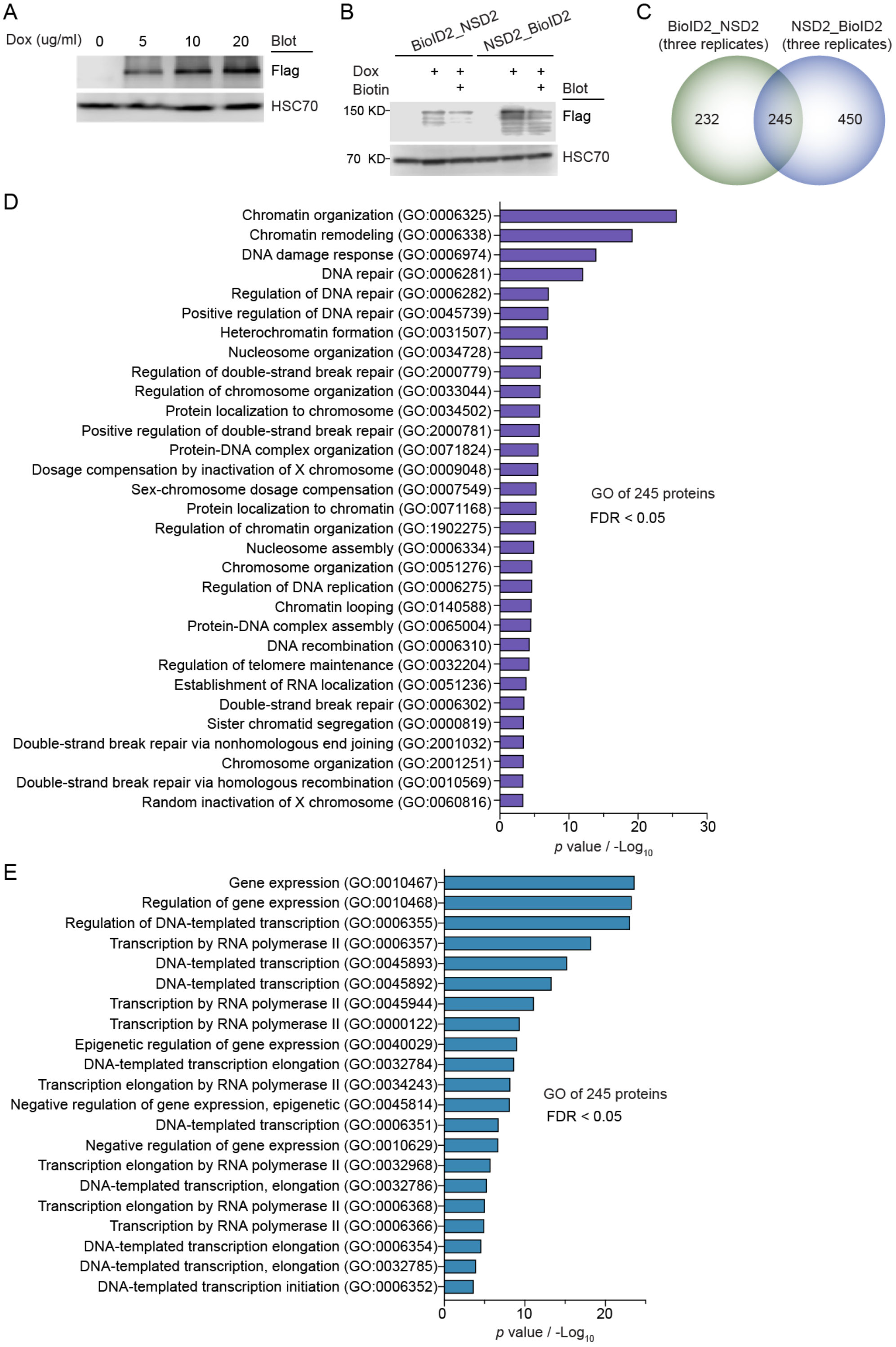


A
Dox (ug/ml) 0 5 10 20
Blot
Flag
HSC70
B
BioID2_NSD2
NSD2_BioID2
Dox + + + +
Biotin + +
Blot
150 KD
Flag
70 KD
HSC70
C
BioID2_NSD2 (three replicates)
NSD2_BioID2 (three replicates)
232
245
450
D
Chromatin organization (GO:0006325)
Chromatin remodeling (GO:0006338)
DNA damage response (GO:0006974)
DNA repair (GO:0006281)
Regulation of DNA repair (GO:0006282)
Positive regulation of DNA repair (GO:0045739)
Heterochromatin formation (GO:0031507)
Nucleosome organization (GO:0034728)
Regulation of double-strand break repair (GO:2000779)
Regulation of chromosome organization (GO:0033044)
Protein localization to chromosome (GO:0034502)
Positive regulation of double-strand break repair (GO:2000781)
Protein-DNA complex organization (GO:0071824)
Dosage compensation by inactivation of X chromosome (GO:0009048)
Sex-chromosome dosage compensation (GO:0007549)
Protein localization to chromatin (GO:0071168)
Regulation of chromatin organization (GO:1902275)
Nucleosome assembly (GO:0006334)
Chromosome organization (GO:0051276)
Regulation of DNA replication (GO:0006275)
Chromatin looping (GO:0140588)
Protein-DNA complex assembly (GO:0065004)
DNA recombination (GO:0006310)
Regulation of telomere maintenance (GO:0032204)
Establishment of RNA localization (GO:0051236)
Double-strand break repair (GO:0006302)
Sister chromatid segregation (GO:0000819)
Double-strand break repair via nonhomologous end joining (GO:2001032)
Chromosome organization (GO:2001251)
Double-strand break repair via homologous recombination (GO:0010569)
Random inactivation of X chromosome (GO:0060816)
GO of 245 proteins
FDR < 0.05
0 10 20 30
$p$ value / -$Log_{10}$
E
Gene expression (GO:0010467)
Regulation of gene expression (GO:0010468)
Regulation of DNA-templated transcription (GO:0006355)
Transcription by RNA polymerase II (GO:0006357)
DNA-templated transcription (GO:0045893)
DNA-templated transcription (GO:0045892)
Transcription by RNA polymerase II (GO:0045944)
Transcription by RNA polymerase II (GO:0000122)
Epigenetic regulation of gene expression (GO:0040029)
DNA-templated transcription elongation (GO:0032784)
Transcription elongation by RNA polymerase II (GO:0034243)
Negative regulation of gene expression, epigenetic (GO:0045814)
DNA-templated transcription (GO:0006351)
Negative regulation of gene expression (GO:0010629)
Transcription elongation by RNA polymerase II (GO:0032968)
DNA-templated transcription, elongation (GO:0032786)
Transcription elongation by RNA polymerase II (GO:0006368)
Transcription by RNA polymerase II (GO:0006366)
DNA-templated transcription elongation (GO:0006354)
DNA-templated transcription, elongation (GO:0032785)
DNA-templated transcription initiation (GO:0006352)
GO of 245 proteins
FDR < 0.05
0 10 20
$p$ value / -$Log_{10}$

### Fig. S6

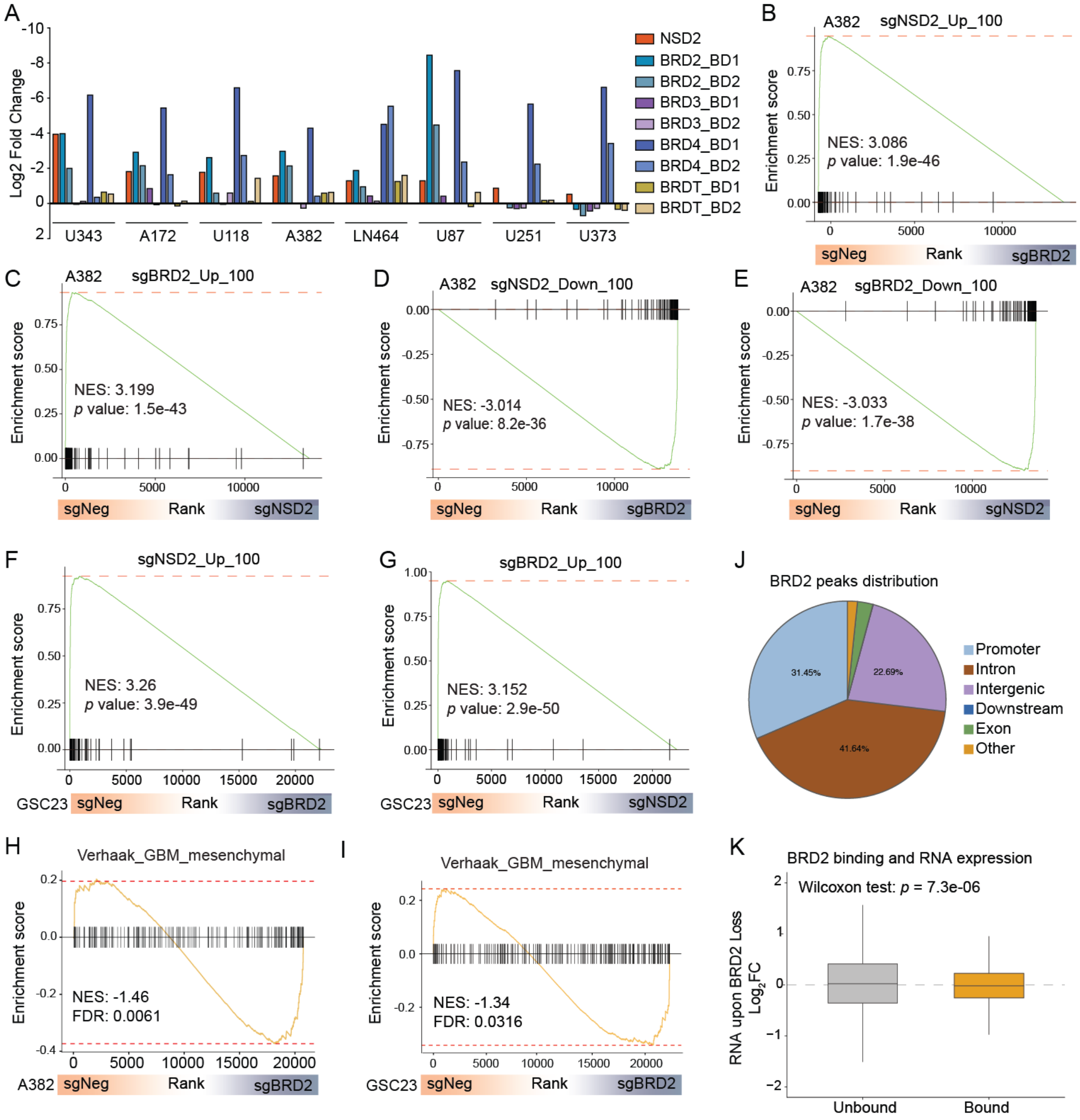

A
Log2 Fold Change
-10
-8
-6
-4
-2
0
2
U343
A172
U118
A382
LN464
U87
U251
U373
NSD2
BRD2_BD1
BRD2_BD2
BRD3_BD1
BRD3_BD2
BRD4_BD1
BRD4_BD2
BRDT_BD1
BRDT_BD2

B
A382 sgNSD2_Up_100
Enrichment score
0.75
0.50
0.25
0.00
NES: 3.086
p value: 1.9e-46
0 5000 10000
sgNeg Rank sgBRD2

C
A382 sgBRD2_Up_100
Enrichment score
0.75
0.50
0.25
0.00
NES: 3.199
p value: 1.5e-43
0 5000 10000
sgNeg Rank sgNSD2

D
A382 sgNSD2_Down_100
Enrichment score
0.00
-0.25
-0.50
-0.75
NES: -3.014
p value: 8.2e-36
0 5000 10000
sgNeg Rank sgBRD2

E
A382 sgBRD2_Down_100
Enrichment score
0.00
-0.25
-0.50
-0.75
NES: -3.033
p value: 1.7e-38
0 5000 10000
sgNeg Rank sgNSD2

F
sgNSD2_Up_100
Enrichment score
0.75
0.50
0.25
0.00
NES: 3.26
p value: 3.9e-49
0 5000 10000 15000 20000
GSC23 sgNeg Rank sgBRD2

G
sgBRD2_Up_100
Enrichment score
1.00
0.75
0.50
0.25
0.00
NES: 3.152
p value: 2.9e-50
0 5000 10000 15000 20000
GSC23 sgNeg Rank sgNSD2

J
BRD2 peaks distribution
31.45%
22.69%
41.64%
Promoter
Intron
Intergenic
Downstream
Exon
Other

H
Verhaak_GBM_mesenchymal
Enrichment score
0.2
0.0
-0.2
-0.4
NES: -1.46
FDR: 0.0061
0 5000 10000 15000 20000
A382 sgNeg Rank sgBRD2

I
Verhaak_GBM_mesenchymal
Enrichment score
0.2
0.0
-0.2
NES: -1.34
FDR: 0.0316
0 5000 10000 15000 20000
GSC23 sgNeg Rank sgBRD2

K
BRD2 binding and RNA expression
Wilcoxon test: p = 7.3e-06
RNA upon BRD2 Loss
$Log_2FC$
2
1
0
−1
−2
Unbound
Bound

### Fig. S7

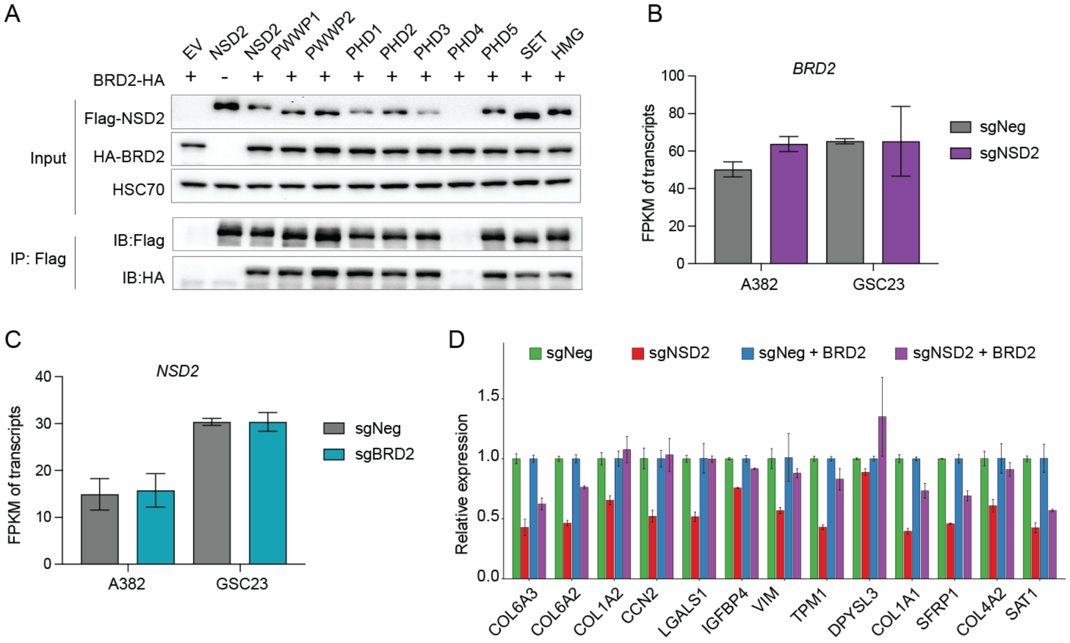


A
EV
NSD2
NSD2
PWWP1
PWWP2
PHD1
PHD2
PHD3
PHD4
PHD5
SET
HMG
BRD2-HA + - + + + + + + + + + +
Input
Flag-NSD2
HA-BRD2
HSC70
IP: Flag
IB:Flag
IB:HA
B
BRD2
FPKM of transcripts
100
80
60
40
20
0
A382
GSC23
sgNeg
sgNSD2
C
NSD2
FPKM of transcripts
40
30
20
10
0
A382
GSC23
sgNeg
sgBRD2
D
sgNeg
sgNSD2
sgNeg + BRD2
sgNSD2 + BRD2
Relative expression
1.5
1.0
0.5
0.0
COL6A3
COL6A2
COL1A2
CCN2
LGALS1
IGFBP4
VIM
TPM1
DPYSL3
COL1A1
SFRP1
COL4A2
SAT1

### Fig. S8

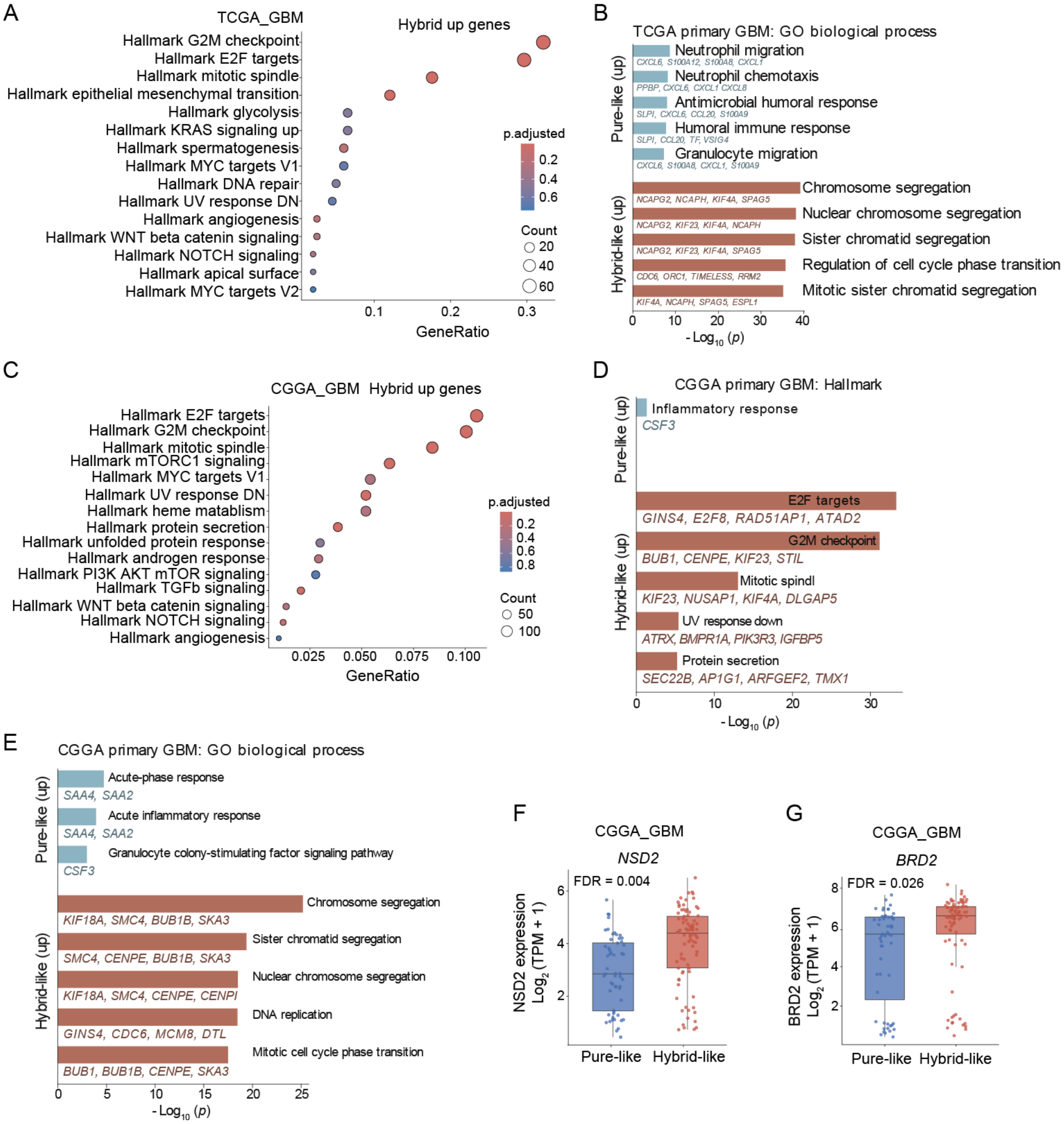


A
TCGA_GBM
Hybrid up genes
Hallmark G2M checkpoint
Hallmark E2F targets
Hallmark mitotic spindle
Hallmark epithelial mesenchymal transition
Hallmark glycolysis
Hallmark KRAS signaling up
Hallmark spermatogenesis
Hallmark MYC targets V1
Hallmark DNA repair
Hallmark UV response DN
Hallmark angiogenesis
Hallmark WNT beta catenin signaling
Hallmark NOTCH signaling
Hallmark apical surface
Hallmark MYC targets V2
0.1 0.2 0.3
GeneRatio
p.adjusted
0.2
0.4
0.6
Count
20
40
60

B
TCGA primary GBM: GO biological process
Pure-like (up)
Neutrophil migration
*CXCL6, S100A12, S100A8, CXCL1*
Neutrophil chemotaxis
*PPBP, CXCL6, CXCL1 CXCL8*
Antimicrobial humoral response
*SLPI, CXCL6, CCL20, S100A9*
Humoral immune response
*SLPI, CCL20, TF, VSIG4*
Granulocyte migration
*CXCL6, S100A8, CXCL1, S100A9*
Hybrid-like (up)
Chromosome segregation
*NCAPG2, NCAPH, KIF4A, SPAG5*
Nuclear chromosome segregation
*NCAPG2, KIF23, KIF4A, NCAPH*
Sister chromatid segregation
*NCAPG2, KIF23, KIF4A, SPAG5*
Regulation of cell cycle phase transition
*CDC6, ORC1, TIMELESS, RRM2*
Mitotic sister chromatid segregation
*KIF4A, NCAPH, SPAG5, ESPL1*
0 10 20 30 40
$-\text{Log}_{10}\ (p)$

C
CGGA_GBM Hybrid up genes
Hallmark E2F targets
Hallmark G2M checkpoint
Hallmark mitotic spindle
Hallmark mTORC1 signaling
Hallmark MYC targets V1
Hallmark UV response DN
Hallmark heme matablism
Hallmark protein secretion
Hallmark unfolded protein response
Hallmark androgen response
Hallmark PI3K AKT mTOR signaling
Hallmark TGFb signaling
Hallmark WNT beta catenin signaling
Hallmark NOTCH signaling
Hallmark angiogenesis
0.025 0.050 0.075 0.100
GeneRatio
p.adjusted
0.2
0.4
0.6
0.8
Count
50
100

D
CGGA primary GBM: Hallmark
Pure-like (up)
Inflammatory response
*CSF3*
Hybrid-like (up)
E2F targets
*GINS4, E2F8, RAD51AP1, ATAD2*
G2M checkpoint
*BUB1, CENPE, KIF23, STIL*
Mitotic spindl
*KIF23, NUSAP1, KIF4A, DLGAP5*
UV response down
*ATRX, BMPR1A, PIK3R3, IGFBP5*
Protein secretion
*SEC22B, AP1G1, ARFGEF2, TMX1*
0 10 20 30
$-\text{Log}_{10}\ (p)$

E
CGGA primary GBM: GO biological process
Pure-like (up)
Acute-phase response
*SAA4, SAA2*
Acute inflammatory response
*SAA4, SAA2*
Granulocyte colony-stimulating factor signaling pathway
*CSF3*
Hybrid-like (up)
Chromosome segregation
*KIF18A, SMC4, BUB1B, SKA3*
Sister chromatid segregation
*SMC4, CENPE, BUB1B, SKA3*
Nuclear chromosome segregation
*KIF18A, SMC4, CENPE, CENPI*
DNA replication
*GINS4, CDC6, MCM8, DTL*
Mitotic cell cycle phase transition
*BUB1, BUB1B, CENPE, SKA3*
0 5 10 15 20 25
$-\text{Log}_{10}\ (p)$

F
CGGA_GBM
*NSD2*
FDR = 0.004
NSD2 expression
$\text{Log}_2\ (\text{TPM} + 1)$
6
4
2
Pure-like
Hybrid-like

G
CGGA_GBM
*BRD2*
FDR = 0.026
BRD2 expression
$\text{Log}_2\ (\text{TPM} + 1)$
8
6
4
2
Pure-like
Hybrid-like
